# Clustering and feature processing can change the accuracy and ranking of spatial domain identification methods

**DOI:** 10.64898/2026.12.26.776909

**Authors:** Bikash Kumar Paul, Sajib Acharjee Dip, Md Kawsar, Abdullah Al Noman, Md Zarzees Uddin Shah Chowdhury, Mohammad Ali Moni, Liqing Zhang

## Abstract

Spatial domain identification methods are ranked by small differences in adjusted Rand index (ARI), often on one dataset. Earlier benchmarks showed rankings change with dataset, seed and clustering algorithm. Clustering starts and seeds on fixed embeddings have not been compared across methods. We ran 19 published methods and three training-free baselines on 24 sections from four technologies and reclustered the embeddings of 14 methods. Across eight clusterings, clustering algorithm and scaling explained about as much within-section ARI variation as the method (18% and 15%). In a separate crossed design, single starts explained 23% and training seeds 11% for four learned methods. Two single starts reversed 29% of method pairs, two R mclust seeds 20% and two training seeds 23% (learned methods: 24%, 19% and 31%). Rank agreement between repeats (Kendall) rose from 0.43 with one start to 0.63 with ten. Two R mclust seeds shared top-50 marker genes with median Jaccard 0.75. A neighbourhood-smoothing baseline led on DLPFC by under 0.01 ARI with one clustering model. One method’s released scripts select the epoch with labels. We recommend reporting the clustering protocol and variance, using at least ten starts, checking rankings with a second clusterer and never selecting runs with labels.

## Introduction

Spatial transcriptomics measures gene expression at thousands of locations in a tissue section while retaining their coordinates. Identifying *spatial domains*, regions with coherent expression such as cortical layers, is one of the first analyses of such data, and many methods have been proposed for it, from Bayesian and probabilistic models (1, 2), spatially aware dimension reduction (3) and neighbourhood-augmented features (4–6) to graph neural networks (7–9) and hierarchical graph variational autoencoders such as HiSTaR (10).

Most of these methods are evaluated on the twelve manually annotated human dorsolateral prefrontal cortex (DLPFC) sections (11) and report median adjusted Rand index (ARI) (12) improvements of a few hundredths over previous methods (8–10). Several methods (for example GraphST, STAGATE and SEDR) share the same last step: the learned embedding is clustered once with the EEE Gaussian mixture of the R package mclust (13). Benchmarks have found that rankings depend strongly on the dataset (14–16), that deep methods vary with the random seed (17), and that preprocessing and clustering choices often matter more than architectural novelty (18); an expert-guided consensus of many methods has been proposed instead of a single ranking (19). Simple and fast pipelines can also be competitive, including neighbour averaging followed by PCA (NichePCA) and graph filtering with a Bayesian mixture (GraphBG) (20, 21). Kang et al. applied four clustering algorithms to the embeddings of graph methods (15), and InSTability mapped where repeated runs disagree (22). What has not been measured across methods is how much ARI changes when only the initialisation or the random seed of the same clustering step changes, with the embedding held fixed, and how this compares with the variation between training seeds.

Compared with earlier benchmarks (14, 15, 17–19, 22), this study measures how much of the variation in ARI within a section comes from the method, the clustering protocol, the clustering start and the training seed, and how often each reverses the order of two methods. It also adds the effect of the R mclust random seed with the embedding held fixed, a comparison of clustering variance with training-seed variance, the link between fit likelihood and ARI in each dataset, and a screen of released code for label use (Supplementary Table S1).

We benchmark 13 published methods and three training-free baselines along three axes, and add six further methods in a separate analysis. *Robustness of the clustering step*: on a *fixed* embedding, how much does ARI change with the random initialisation of the mixture model, with the random seed of R mclust and with the clustering algorithm, and does selecting fits by likelihood help? *Accuracy*: how do the methods compare across four technologies when their embeddings are clustered in the same way, and how does this change with each method’s own clustering? *Reproducibility*: do published results reproduce with the released code (here HiSTaR’s DLPFC results), and does released code select models using the labels? The study design is summarised in Figure 1. We find that, within a section, the clustering algorithm and scaling explain about as much of the variation in ARI as the method, and that, over nine methods of which five are training-free, a single clustering start or R mclust seed reverses about as many close pairs of methods as a training seed (fewer among the four learned methods). The range of ARI over random starts or R seeds of the clustering step on one fixed embedding (0.16 and 0.11 on average) is larger than most differences between method means. Both the clustering algorithm and the feature processing before it can reorder methods. Other clusterers reordered them on the unchanged embeddings, and z-scoring the embeddings and keeping 20 principal components also reordered them. With the benchmark clustering, a neighbourhood-smoothing baseline was at the top on the DLPFC sections, within 0.01 ARI of three other methods; with seven other clusterings it ranked fourth to thirteenth there. It was not ahead on the other datasets, on whole-brain MERFISH sections with atlas labels, or on small simulated domains. We also find that released code of one method selects its reported epoch with the labels. Because the baseline was chosen after the first results were seen, we planned four further tests before running them: six added methods, whole-brain MERFISH sections, a simulation of domain size, and an equal tuning budget for the training-free methods.

**Figure 1.**
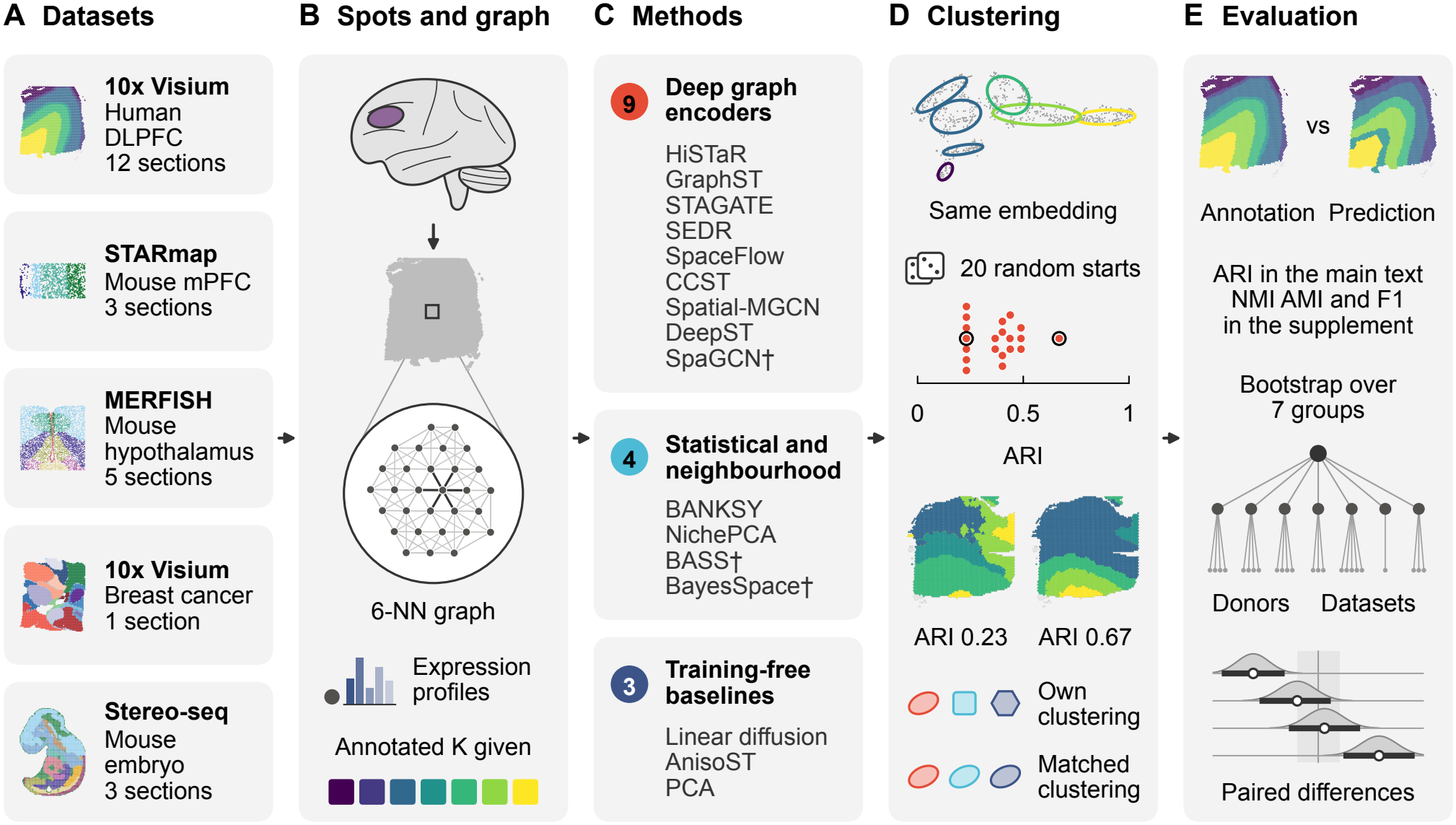
Study design. **(A)** The five datasets, one card each, with one example section coloured by its annotation (used only for scoring): human DLPFC on 10x Visium (section 151673; viridis, one step per layer), mouse mPFC profiled by STARmap (section BZ5), mouse hypothalamus profiled by MERFISH (Bregma *−*0.14), human breast cancer on 10x Visium (block A section 1) and a mouse embryo profiled by Stereo-seq (E9.5); breast cancer classes are grouped by type and Stereo-seq tissues coloured as in the supplementary maps. **(B)** One example section (DLPFC 151673; the brain marks the DLPFC): each spot or cell carries an expression profile; the training-free baselines use the six-nearest-neighbour graph, and other methods build their own graph as documented (preprocessing: normalisation, 2000 highly variable genes and PCA with 200 or 50 components; the baselines use the top 30 and BANKSY 20). The annotated number of domains *K* is given to every method; the annotation itself is used only for scoring (E), for choosing the baseline settings on the development sections and for the label-selected Spatial-MGCN epoch that we report as a contrast. **(C)** 13 published methods and three training-free baselines in three families (count in the badge), run with their released code (HiSTaR as a port, CCST re-implemented) and documented settings; BANKSY with *λ* = 0.2 and 0.8; ^*†*^ , labels only, no embedding. Family colours mark methods only (Figures 1, 2, 4, 5 and 6); tissue maps use separate domain colours. **(D)** Each embedding is clustered with the method’s own default clustering (different glyphs) and with a matched clustering (one glyph repeated: the same 20-start Gaussian mixture for every method); single-start refits and R mclust with different random seeds measure the variance of the clustering step. Top: an embedding drawn as grey points with Gaussian-mixture ellipses coloured by the layer most of their spots belong to (linear diffusion on 151673, t-SNE view; illustration). Below: one fixed HiSTaR embedding of DLPFC section 151669 refitted from 20 random starts (one dot per start, ARI on a 0–1 axis; rings mark the worst and best start) and the domains of the worst and best start (this embedding has one of the largest ranges; the mean range over all embeddings is 0.16). **(E)** Predicted domains (here linear diffusion, seed 0, on section 151673, clusters matched to layers) are compared with the annotation; ARI is the main metric, and NMI, AMI, macro-F1 and the spatial and cost metrics are reported in the Supplementary. Differences between methods are summarised with a bootstrap over the seven groups (three DLPFC donors and four datasets) and read against an equivalence margin (grey band; schematic); paired differences are shown as half-eyes (density, interval bar and estimate). Alt text: a five-column workflow from the datasets and the spot graph through three method families and repeated clustering of one embedding to the evaluation against the annotation.

## Materials and Methods

### Data

#### DLPFC (10x Visium)

Twelve sections from three donors (11): seven layers (five for donor 2) drawn by hand from cytoarchitecture and marker genes, as the `layer_guess_reordered` labels of the spatialLIBD annotation (23) distributed with the SEDR analyses. The 12 sections are two pairs of adjacent sections from each of three donors, so the donor is the unit of analysis. **STARmap mouse medial prefrontal cortex**. Three sections (about 1050 cells, 166 genes) (24) with four layers (L1, L2/3, L5, L6; the prelimbic cortex has no L4) annotated by the BASS authors from spatial expression patterns and the Allen Mouse Brain Atlas (25). **MERFISH mouse hypothalamus**. Animal 1, five sections from Bregma −0.04 to −0.24 (about 5500 cells, 155 genes) (26) with eight annotated structures (V3, BST, fx, MPA, MPN, PV, PVH, PVT), which mix nuclei, a fibre tract and a ventricle. Both the STARmap and the MERFISH annotations were drawn by the BASS authors (25), whose method is benchmarked here; we therefore also report the main analysis with both datasets (and Stereo-seq, whose annotation is a clustering) left out. **Human breast cancer (10x Visium)**. Block A Section 1 of the 10x Genomics demonstration data (27) (3798 spots), with 20 regions drawn from the H&E image by the SEDR authors (28); these are separate patches of four classes (ductal and lobular carcinoma *in situ*, invasive ductal carcinoma, tumour edge and healthy tissue), so the 20-region score mostly rewards finding contiguous patches. **Mouse embryo (Stereo-seq)**. Three sections of the MOSTA atlas (29) at bin50 resolution (about 25 µm): E9.5 E1S1 (5913 bins, 12 annotated tissues), E10.5 E2S1 (8494 bins, 18) and E10.5 E1S1 (18,408 bins, 13), with the published tissue annotation, which was made by spatially constrained Leiden clustering of the same expression data and then named from marker genes (29). All shared settings were fixed before the breast cancer and Stereo-seq data were analysed. In total, 24 sections from four technologies (Supplementary Table S2; Supplementary Note 1; label provenance in Supplementary Table S3).

### Preprocessing

DLPFC, breast cancer and Stereo-seq (whole transcriptome; Stereo-seq bins without counts removed): genes in fewer than 50 spots or with fewer than 10 counts were removed, 2000 highly variable genes were selected (Seurat v3 flavour (30)), counts were library-size normalised, log-transformed and scaled, and reduced to 200 principal components (PCs). STARmap and MERFISH (targeted panels): all genes, same normalisation, 50 PCs. All methods received the same input where they accept one; BANKSY used the log-normalised genes, and SpaGCN, GraphST and the other published methods used their own documented preprocessing of the same raw counts. No method used the histology image (31). The true number of domains was given to every method, and unannotated spots were excluded from evaluation.

### Methods

Methods were chosen to cover the main families of spatial domain identification with maintained public code that runs on CPU; this rule leaves out methods that need a GPU, which we note as a limit. Eleven methods were run with their released code. HiSTaR was re-implemented in PyTorch from the released code and CCST was re-implemented, because the released code does not run in the shared environment; the HiSTaR port was checked against the official code (Results), CCST was not checked against the original. We tried to reproduce HiSTaR’s DLPFC results because this study started from it. It was chosen before the benchmark, not from its results. Methods ran with default or tutorial settings on one CPU thread (except the reruns on the second server, see below); none was tuned by us per dataset, but some tutorial settings are technology-specific (GraphST’s Stereo-seq mode; BASS selects its own 3000 spatially variable genes and reuses its DLPFC settings on breast cancer and Stereo-seq). Versions, settings and deviations from the tutorials (for example the neighbourhood radius, expressed in spot spacings so that it transfers across technologies) are listed in Supplementary Table S4 and Supplementary Note 2.

- **Deep graph encoders**. HiSTaR (10) (our PyTorch port of the released code with the documented benchmark settings: cross-level weight 0.3, 200+200 epochs), GraphST (9) (official package and tutorial: 600 epochs, 20-PC projection, R mclust; with and without its label refinement; on Stereo-seq its documented setting for Stereo-seq data, `datatype=‘Stereo’`), SpaGCN (7) (tutorial without histology, Louvain (32) resolution search to the true number of domains), STAGATE (8), SEDR (28), SpaceFlow (33), CCST (34), Spatial-MGCN (35) and DeepST (36). Spatial-MGCN’s released test script reports the epoch with the highest ARI against the annotation. In the benchmark we use its final epoch (label-free); the label-selected value and three label-free stopping rules are reported separately.
- **Statistical and neighbourhood methods**. BANKSY (4) (official `pybanksy,` 18 neighbours on every dataset, *m*_max_ = 1, 20 PCs; *λ* = 0.8, its setting for domain segmentation, and *λ* = 0.2, its setting for cell typing, included for reference), NichePCA (20) (a published training-free method: neighbour aggregation and PCA, tested by its authors on single-cell data), and the Bayesian models BASS (25) and BayesSpace (1), which cluster internally. In the main benchmark BayesSpace was run on the Visium sections (STARmap and MERFISH have no lattice); its square-lattice setting on the Stereo-seq bin50 grid is reported as a separate analysis (Further analyses).
- **Training-free baselines**. In *linear diffusion* (standard graph Laplacian smoothing) the top 30 PCs *H*^(0)^ are smoothed on the spatial six-nearest-neighbour graph, with *A* its adjacency matrix and *D* its degree matrix,

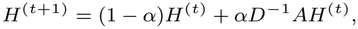

for *t* = 0, … , *T* − 1, with *α* = 0.5 and *T* = 10. On the square Stereo-seq grid each bin has four neighbours at one spacing and four diagonal neighbours at 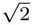 spacings, so the six-nearest-neighbour rule keeps two of the four diagonal bins, chosen by the order of the neighbour search (the same on every run); the graph is then made symmetric. *AnisoST* uses the same scheme with edge weights recomputed at every step,

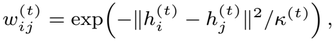

with *κ*^(*t*)^ the median squared edge difference (Perona–Malik-type edge-preserving diffusion (37); a similar idea has been used inside a deep model (38)). *PCA* without smoothing is the nonspatial reference. All baseline settings were fixed on DLPFC donor 1 before any other data were analysed (sensitivity on DLPFC: Supplementary Figure S1).

Seeds: three per section for most methods; one for STAGATE, CCST, Spatial-MGCN and BASS in the published pipelines and for GraphST on DLPFC, and one run per section for BayesSpace (Supplementary Table S5). The breast cancer and Stereo-seq sections were run only in the standardised runner described below, with three seeds per method (two for CCST on the largest Stereo-seq section, where one run takes more than 5 h; one run for BayesSpace). No method returned identical results for all seeds on every section, so none fixes all its random seeds internally; STAGATE, GraphST and SEDR fix the seed of their R mclust call (Results).

#### Memory-capped jobs

On these two datasets jobs ran one at a time with a memory cap of 12 GB on a 15 GB machine; the earlier runs on the first three datasets had no cap (the largest, BayesSpace on DLPFC, used 12.5 GB). BASS, GraphST, NichePCA, Spatial-MGCN and DeepST exceeded the cap or were stopped by the free-memory guard on the largest Stereo-seq section (18,408 bins), as did DeepST seeds 1 and 2 on E10.5 E2S1; these 17 jobs were rerun with the same code and settings on a second server with 125 GB RAM (CPU only, a different processor; the thread count was not restricted). On that server, GraphST’s call to R mclust was wrapped for a newer software stack; it gave identical labels on two test embeddings (Supplementary Note 3). Their accuracy and peak memory are reported with the rest; their run times are not compared with the others. DeepST on E10.5 E2S1 has seed 0 from the benchmark machine and seeds 1 and 2 from the second server (ARI 0.35, 0.40, 0.40), so host and seed are confounded for that section. Rerunning seed 0 on the second server gave the same ARI for linear diffusion (difference 0.000) and a difference of +0.016 for DeepST, so the host effect is of the size of seed variation for that method.

### Neutrality

The authors developed AnisoST, and linear diffusion and PCA are its ablations; the authors did not develop any of the published methods. To limit bias, all baseline settings were frozen on the four sections of DLPFC donor 1, every published method was run with documented benchmark settings (changes in Supplementary Table S4), and all comparisons are repeated without the six development sections (those four and the first STARmap and MERFISH sections, used to test the pipelines).

### Clustering protocols

We distinguish four kinds of implementation: native code (the released package or repository), ports (HiSTaR, our PyTorch port of the released code, also compared with the official code; CCST, our re-implementation), wrappers (the R mclust call of GraphST and STAGATE on the second server, equivalence-checked; Supplementary Note 3) and benchmark-assigned clustering (the 3-start Gaussian mixture we use as default for HiSTaR and BANKSY, whose pipelines use R mclust and Leiden). *Default clustering*: the clustering step of each method’s pipeline. This is R mclust (EEE) for GraphST, STAGATE and SEDR; a 3-start scikit-learn Gaussian mixture with tied covariance (39) for the three baselines and, as our choice, for HiSTaR and BANKSY (whose own pipelines use R mclust and Leiden, respectively; HiSTaR with R mclust is reported in the reproduction section); Leiden (40) or *k*-means for SpaceFlow, NichePCA, CCST, Spatial-MGCN and DeepST (how each reaches the number of domains is given in Supplementary Table S4); and the internal model for SpaGCN, BASS and BayesSpace. *Matched clustering* (primary analysis): every embedding clustered with the same tied-covariance Gaussian mixture (the model that R mclust calls EEE, fitted in scikit-learn with *k*-means starts) from 20 random starts, keeping the fit with the highest log-likelihood (label-free). SpaGCN, BASS and BayesSpace output no embedding and keep their own clustering under both protocols. Because this mixture is also the baselines’ own clustering, we repeated the comparison of methods with *k*-means on the seven sections of the crossed design (below) and with seven other clusterings of every seed-0 embedding, unchanged and z-scored (Additional analyses (viii)). Every Gaussian mixture in this study (default, matched, initialisation and crossed-seed fits) was fitted with scikit-learn 1.9.1 to the embedding as output by the method, without rescaling or a further dimension reduction (20 dimensions for GraphST and BANKSY, 28 for DeepST, 30 for the three baselines, NichePCA, STAGATE and CCST, 32 for SEDR, 40 for HiSTaR, 50 for SpaceFlow and 64 for Spatial-MGCN), with a tied covariance matrix, 10^*−*5^ added to its diagonal (covariance regularisation), each start initialised by one *k*-means run with the start’s random seed, and EM stopped when the mean log-likelihood changed by less than 10^*−*3^ or after 100 iterations. On the seed-0 embeddings of the crossed experiment (63 embeddings), 1,260 of 1,260 single-start fits converged before the iteration limit (median 17 iterations, maximum 53), as did 63 of 63 matched (20-start) fits. *Initialisation experiment*: one seed-0 embedding per section and method, refitted 20 times with a single random start each (14 methods and baselines that output an embedding). *R mclust experiment*: R mclust 6.0.1 (`Mclust(Z, G = k, modelNames = “EEE”`)) on the same embeddings, (i) with its default initialization under ten R random seeds and fixed row order, (ii) initialised on all observations (`initialization = list(subset = 1:n`)), and (iii) the same after adding Gaussian noise with 1% of each feature’s standard deviation, five times.

### Evaluation and statistics

ARI against the reference annotation (drawn by hand for DLPFC and breast cancer, by the BASS authors for STARmap and MERFISH, and by clustering for Stereo-seq; see Data) is the primary metric; NMI (41) gave a nearly identical ranking of methods (Spearman *ρ* = 0.97 between method means; 5 of the top five kept their places; Supplementary Table S6), and further agreement, spatial and label-free metrics are in Supplementary Table S7 (definitions in Supplementary Note 4). Clusters are matched to annotated domains with the Hungarian algorithm (42) only for per-domain metrics and display. For every method and section we average over seeds. Sections are not independent (the 12 DLPFC sections come from three donors; the STARmap, MERFISH and Stereo-seq sections come from one study each), so the unit of analysis is the group: 7 groups (three DLPFC donors, STARmap, MERFISH, breast cancer and Stereo-seq). Five of the seven groups are brain tissue and three are DLPFC (43% of the weight), so the overall comparison weights brain data most; we therefore also report each dataset separately, an equal-weight mean over datasets, and the analysis without DLPFC. For each method we estimate the difference in mean ARI from linear diffusion. This reference was chosen after the means were seen, which makes the differences larger than they would be with a reference fixed in advance, so these comparisons are exploratory. Intervals come from a hierarchical bootstrap (43) (5000 resamples of groups, then of sections within a group; the estimate is the equal-weight mean of group means) with 95% percentile intervals (Supplementary Note 5). Because 7 groups are few for percentile intervals, we also give an exact sign-flip test over groups for each comparison (all 2^7^ sign patterns of the group effects; smallest possible two-sided *P* = 0.016, and 0.125 with four groups), with Holm adjustment (44) over the 16 comparisons. The test assumes that groups are independent and that, with no true difference, each group effect is as likely to be positive as negative. A method is called equivalent to the reference if the 90% interval lies within ±0.03 ARI (45), about the size of the improvements usually reported. Given the observed between-group spread, this study was too imprecise to show equivalence: for a zero difference the 90% interval would fit within it only with about 22 to 79 groups (between-group standard deviations of the differences at their 25th and 75th percentiles). Ranks and the probability of ranking first come from a separate loop of the same design. The analysis is repeated without the development sections (DLPFC donor 1 and the first section of STARmap and MERFISH). Changes between clustering protocols are tested over groups with the exact sign-flip test. A Wilcoxon signed-rank test (46) over sections, Holm-adjusted over the 14 methods, is reported as a descriptive check, because sections are nested in donors and studies. Run time and peak memory were measured in a standardised runner that gives every method the same input (process-tree sampling, one CPU thread per job; Supplementary Note 3); its accuracy agrees with the published pipelines to within the differences listed in Supplementary Table S8. For the first three datasets the accuracy analyses use the published pipelines; for breast cancer and Stereo-seq they use the runner, which records both the method’s own clustering and matched clustering. In the runner the three baselines are clustered with the 20-start mixture (their runner value equals matched clustering), not the 3-start mixture of their pipelines.

### Further analyses

Each further analysis was planned in a file written before it was run (file names, commit hashes and dates are listed in the code release); these plans were made after the main results were known and were not registered with a third party. They ran on the second server (125 GB RAM, CPU only) with a cap of 30 GB per job; jobs above the cap are reported as memory-limit failures, and failed jobs were repeated with unchanged settings only when the failure was an infrastructure kill (the server’s guard stops jobs when the shared machine runs low on memory; peak memory below 80% of the cap). No setting of any earlier method was changed.

#### Added methods

CellCharter (5) (scVI latent space, neighbour aggregation over three layers, Gaussian mixture), MENDER (6) (tutorial workflow), SpatialPCA (3) (DLPFC tutorial settings on every dataset; its fast approximation above 5000 spots), PRECAST (2) and DR-SC (47) (package tutorials), Novae (48) (zero-shot use of the pretrained human or mouse model, no fine-tuning) and a multi-sample BASS fit of all sections of a DLPFC donor or of the MERFISH animal (the authors’ setting; the single-section BASS of the main benchmark is unchanged). All were run on the 24 sections with three seeds where they apply, with their own clustering. GraphBG could not be installed (it requires a Python version not available on the server) and is not reported.

#### Held-out data

Three coronal sections of one adult mouse brain profiled by MERFISH (Allen Brain Cell Atlas, Zhuang-ABCA-1, 1122 genes) (49), chosen by a fixed rule (the 25th, 50th and 75th percentile along the anterior–posterior axis among sections with more than 20,000 cells; 26,940, 32,047 and 29,220 cells). Labels are the CCF divisions (11, 11 and 7 domains) of the registration of each cell to the Allen Common Coordinate Framework made by the atlas authors and distributed with the data (49); this is a reference-atlas annotation, not derived from expression clustering. Cells without a CCF assignment were excluded from scoring; fibre tracts and the ventricles are CCF divisions and were scored as domains. All 13 methods and the baselines ran with unchanged settings (targeted-panel path) and three seeds, with their own clustering. Two further datasets from the SDMBench release (14), osmFISH somatosensory cortex (50) (one section, 33 genes) and BaristaSeq visual cortex (51) (three slices, 79 genes), are reported separately and descriptively, because the derivation of their labels is not documented in that release.

#### Simulation of domain size

120 × 120 lattices with six domains whose expression profiles are those of the six cortical layers of DLPFC section 151507 (a development section), with negative binomial counts (dispersion 0.5). Geometry A repeats the six layers as bands *m* ∈ {1, 2, 4, 7} times (narrower bands with larger *m*); geometry B cuts the lattice into square blocks of side *w* ∈ {3, 5, 8, 12, 20} spot spacings with random domain labels. Five tissues per setting and three seeds per method. The primary contrast is Δ = ARI(linear diffusion) − ARI(PCA), with 95% intervals from a bootstrap over the five tissues. Hypotheses: H1, Δ falls from *m* = 1 to *m* = 7 by more than 0.03; H2, Δ is smallest for random blocks of side 3 and lower than for *m* = 7 by more than 0.03. Eight methods ran the full design; the seven most expensive (BASS, STAGATE, GraphST, DeepST, CCST, Spatial-MGCN, SpaceFlow) ran one tissue per setting with seed 0 and are reported descriptively. SEDR failed on every simulated tissue (an error inside its R mclust call). BayesSpace was not part of the planned design and was not run on the simulated lattice; its square-lattice setting was run on the Stereo-seq sections (below).

#### Equal-tuning arm

Every training-free method (linear diffusion, AnisoST, PCA, BANKSY and NichePCA) received the same budget: ten settings fixed in advance (setting 0 is the benchmark setting; for BANKSY the grid contains both recommended *λ*), each run once on the six development sections. A rule fixed in advance chose for each method the setting with the highest mean, over the three development datasets, of the per-dataset mean ARI; the choice was committed before the tuned run, which used all 24 sections and three seeds. The primary comparison is tuned linear diffusion minus each tuned method on the 18 test sections (six groups), with the hierarchical bootstrap above. The deep and Bayesian methods were not tuned.

#### Crossed training and clustering seeds

On seven sections (one per DLPFC donor, STARmap BZ9, MERFISH Bregma −0.14, breast cancer and Stereo-seq E9.5 E1S1) we trained nine methods with five seeds each (linear diffusion, AnisoST, PCA, BANKSY *λ* = 0.8, NichePCA, HiSTaR, GraphST, STAGATE and SpaceFlow; SEDR, DeepST, CCST and Spatial-MGCN were not part of the planned design, and SpaGCN, BASS and BayesSpace return no embedding), saved every embedding, and clustered each with 20 single-start tied Gaussian mixtures and 20 single-start *k*-means fits (*k*-means++ seeding) without rescaling. For each section and method we report the standard deviation of ARI over starts within an embedding (averaged over seeds) and the standard deviation over seeds of the restart-averaged ARI, corrected for finite restart sampling (variance minus mean within-variance/20, truncated at zero). For the training-free methods the only source of seed variation is the randomised PCA. Likelihood (or inertia) selection was evaluated over the first 1, 3 and 20 of the same starts.

#### MOSTA Cavity sensitivity

The original methods were rerun with seed 0 and unchanged settings on the three Stereo-seq sections, and each prediction was scored on all annotated bins and with the Cavity bins excluded from scoring only (prediction and graph unchanged).

#### Additional analyses

(i) Spatial-MGCN with three label-free stopping rules applied to one run per section and seed: its default epoch, a loss-plateau rule and the final epoch. (ii) The official HiSTaR code (its own environment, pinned commit) on the 12 DLPFC sections with three seeds, against our port. (iii) Linear diffusion and DeepST rerun with seed 0 on one Stereo-seq section on the second server, to measure the effect of the host. (iv) BayesSpace with its square-lattice platform setting (`platform = “ST”`, which also sets the package default smoothing parameter *γ* = 2 instead of 3; other settings as on Visium) on the three Stereo-seq sections with three seeds and the 30 GB cap, compared with the benchmark methods on the sections it completed (matched clustering where a method outputs an embedding, its own clustering otherwise). (v) Spatial-MGCN rerun with seed 0 on the 20 sections of the label-selection comparison and the breast cancer section, recording the ARI of the *k*-means clustering after each of its 201 epochs (the adapter was not changed; its call to the ARI function was logged). (vi) The comparison of linear diffusion and PCA by distance to the nearest annotation boundary and by domain size repeated in physical units where the coordinate unit is documented: Visium (100 µm between spot centres), Stereo-seq bin50 (25 µm bins) and MERFISH (coordinates in micrometres); STARmap, whose coordinate unit is not documented in the distributed data, is excluded. Distance to the nearest spot of another domain was binned at 100, 250 and 500 µm, and the area of each annotated domain (its number of spots times the convex-hull area of the section divided by its number of annotated spots) at 0.1, 0.5 and 2 mm^2^; the bins were set before this analysis was run. (vii) For the added methods, the number of predicted clusters of every run and the share of the largest cluster, to find collapsed outputs. (viii) Re-clustering with other clusterers: the seed-0 embedding of every method that outputs one, on all 24 sections, and on the three whole-brain MERFISH sections, was clustered into *K* clusters with *k*-means (50 starts), Leiden on a 15-nearest-neighbour graph with the resolution found by bisection to give *K* clusters (the closest number when no resolution gave exactly *K*), and R mclust 6.1.3 (EEE) initialised on all observations (on the whole-brain sections, with the default initialisation and a fixed seed), in two arms: on the unchanged embedding, as the benchmark mixture sees it (no centring, scaling or dimension reduction), so that only the clustering algorithm differs from the benchmark; and after z-scoring each dimension and keeping the top 20 principal components, where a tied Gaussian mixture (20 starts, as in the benchmark) was also fitted. The benchmark clustering of the unchanged embedding was regenerated for comparison. The benchmark runs stored labels and scores but not embeddings, so the seed-0 embeddings were regenerated (63 came from the crossed design). SEDR’s regenerated runs failed in its own clustering step (an error inside its R mclust call), so its embeddings were computed again with its unchanged code and only that final call bypassed; its benchmark results are unchanged. The analysis plans were committed before the runs, including how the unchanged arm would be read: the clustering algorithm alone would be taken to reorder methods if the order under any of the three clusterers of the unchanged embedding had a Spearman correlation below 0.8 with the benchmark order. (ix) Spread of the 20-start protocol: 200 single-start fits of the tied Gaussian mixture on each of the 63 seed-0 embeddings of the crossed design, from which 50 random sets of 20 starts were drawn (10 disjoint sets as a check) and the best-likelihood fit of each set was scored. (x) Depth thinning: the breast cancer section and the three Stereo-seq sections were thinned binomially to 3000, 1000 and 300 counts per spot (each count kept with probability target over total; spots below the target unchanged; three thinning seeds), preprocessed as before and run with linear diffusion and PCA, both with matched clustering. (xi) Sources of variation (planned in one file before they were run; they use the records of the analyses above, and only the marker-gene analysis needed new fits). *Variance shares*. On the crossed design (nine methods, seven sections, five training seeds, 20 single starts of the Gaussian mixture; *k*-means as a check), ARI was decomposed into section, method, method × section, training seed (within method and section) and start (the residual), all random; the components were estimated from the expected mean squares of the balanced design, which equal the REML estimates when none is negative (lme4 (52) gave the same shares to within 0.1 percentage points). The decomposition was repeated with the best-likelihood fit of each block of five starts (four blocks per embedding) in place of the single starts. On the re-clustering records of (viii) (14 methods, 24 sections, four clusterers, unchanged and z-scored; 2,688 values), ARI was decomposed into section, method, clusterer, scaling, method × clusterer, method × scaling, method × section and a residual by the sums of squares of the balanced analysis of variance, with sections weighted so that the seven groups count equally and 95% intervals from 2000 bootstrap resamples of the groups (approximate with seven groups). Shares are of the variation within sections; *clustering and scaling* is the sum of the clusterer and scaling terms and their interactions with the method. *Pairs that swap order*. For every section and pair of methods, the probability that the sign of their ARI difference differs between two repeats that differ in one thing only (two single starts, two best-of-20 picks drawn from the 200 starts of (ix), two R mclust seeds, two training seeds each with the best of 20 starts), using distinct draws and counting ties as no swap; for the clusterer and the scaling, the share of pairs whose order differs between the benchmark mixture and each other clusterer, and between the unchanged and z-scored arm of each clusterer. Rates are means over sections with equal weight per group, for all pairs and for pairs whose benchmark gap is under 0.05 ARI. The rates were also computed for the pairs of the four learned methods, for R mclust without the STARmap section (where its seed has no effect), and for training seeds with ARI averaged over their 20 starts instead of the best fit; ratios of rates are taken from the rounded rates. *Number of starts*. For *n* = 1, 3, 5, 10, 20 and 50, two disjoint random sets of *n* of the 200 starts per embedding (500 draws), the best-likelihood fit of each set, and per section the Kendall correlation between the two orders of the nine methods and whether the first method is the same; reference: the same quantities between two training seeds (all ten pairs). *Marker genes*. On the 12 DLPFC sections, the seed-0 embeddings of GraphST and STAGATE were refitted with R mclust 6.1.3 (EEE, default initialisation) with the ten seeds of the seed experiment, keeping the labels. Every refit reproduced the ARI stored from that experiment, which used version 6.0.1, and on section 151673 the two versions gave identical labels for all 20 fits; the top 50 marker genes of each domain were found with a Wilcoxon test (scanpy (53); counts per 10,000, log-transformed, genes detected in at least 10 spots). For each pair of seeds, domains were matched with the Hungarian algorithm and the Jaccard overlap of their top-50 sets was averaged over the matched domains; for each fit, the same overlap was computed with the markers of the manual layers.

## Results

### The random start of the clustering step changes ARI on a fixed embedding

Figure 2A shows the ARI of 20 single-start fits of the same mixture model on each fixed embedding. Across the 336 embeddings of 14 methods and baselines, the ARI range over 20 starts within an embedding was 0.16 on average and reached 0.60 (SEDR, DLPFC section 151672); it exceeded 0.03 ARI, about the gaps usually reported between methods, for 317 of the 336 embeddings (median 0.14; Figure 2E); on the seven sections of the crossed design the standard deviation over starts was 0.045. The training-free baselines were not immune: the mean range was 0.18 for linear diffusion, against 0.09 for SpaceFlow and GraphST and 0.22 for BANKSY *λ* = 0.8 (Supplementary Table S9). Two single starts differed by 0.05 ARI on average (standard deviation over starts 0.05). The best of the 20 fits by ARI exceeded the average single fit by 0.07, and the best of 3 and of 5 by 0.04 and 0.05. Choosing a clustering run by its agreement with the labels, even by trying a few seeds, would inflate a result by about as much as the gains usually reported between successive methods. Every fit for three representative methods is shown in Supplementary Figure S2.

**Figure 2.**
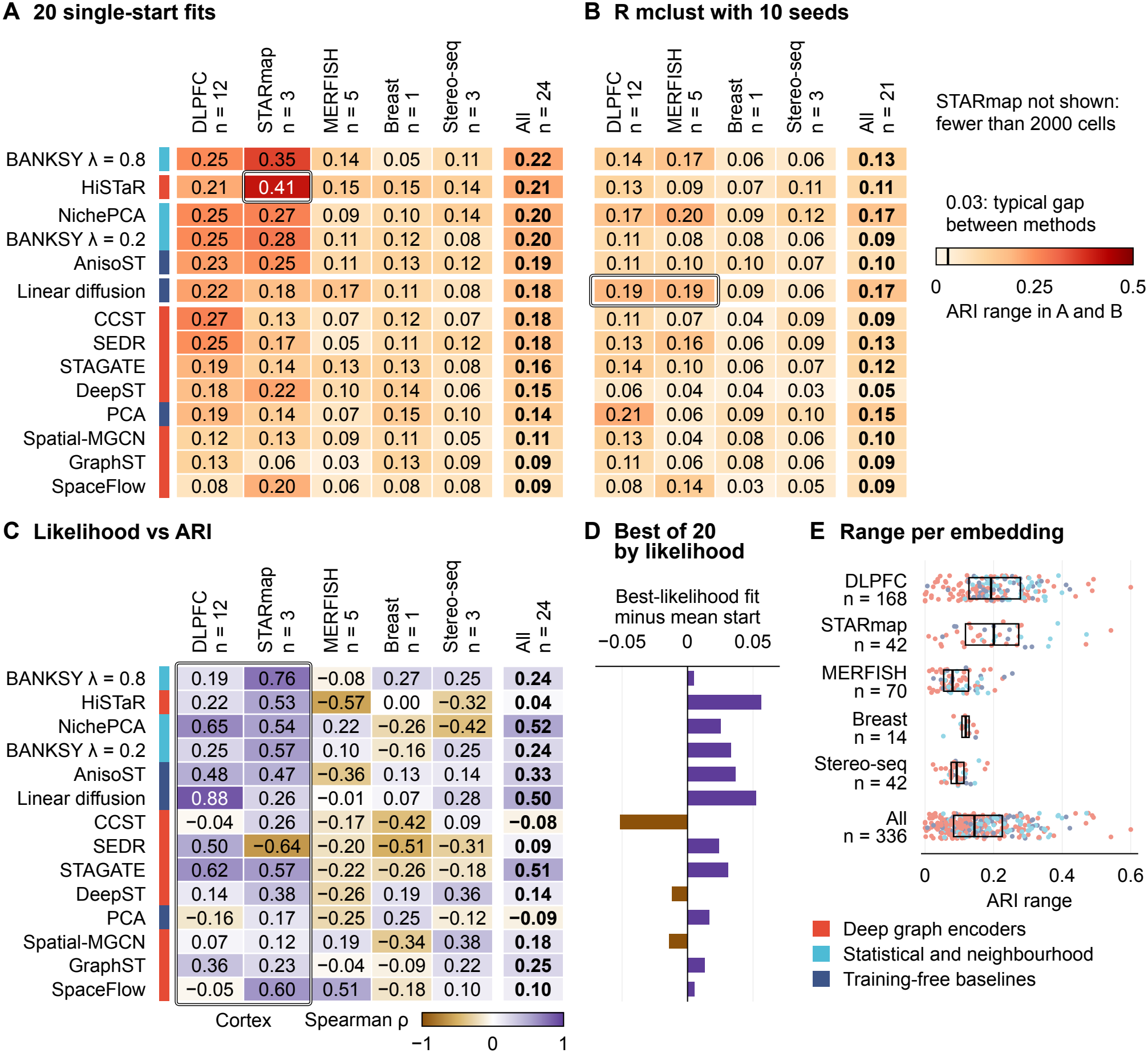
The clustering step varies on fixed embeddings (14 methods and baselines that output an embedding). **(A)** Mean ARI range (maximum minus minimum) over 20 single-start fits of the same Gaussian mixture on one fixed embedding; rows are ordered by the mean range over all sections, the same order in A to D. **(B)** Mean ARI range of R mclust with its default initialisation over ten R random seeds. STARmap is not shown: its sections have fewer than 2000 cells, R mclust initialises on all cells and the seed has no effect; the “All” column averages the 294 embeddings with more than 2000 observations, as the text. The range under 1% noise is given in Supplementary Table S12. **(C)** Median Spearman correlation between the log-likelihood and the ARI of the 20 fits in A (positive: better-fitting mixtures agree better with the annotation). In A and B each cell is the mean over the sections of one dataset, in C the median over sections; headers give the number of sections; “All” (bold, after a gap) summarises all sections. **(D)** ARI of the best-likelihood fit of the 20 minus the mean ARI of the 20 single starts, mean over the 24 sections, in the rows of C; purple, the best-likelihood fit is higher; brown, lower. **(E)** ARI range of each embedding (one dot per method and section, in the method’s family colour; box: interquartile range and median) by dataset; *n*, number of embeddings. Over the 20 starts the standard deviation was 0.05 on average and two single starts differed by 0.05 ARI on average. Boxes: the cells named in the text (the largest cell mean, HiSTaR on STARmap, in A; linear diffusion on DLPFC and MERFISH in B; the two cortex datasets in C, labelled Cortex); the Spearman *ρ* colour bar for C is below C; mark on the range colour bar: 0.03 ARI, about the gaps usually reported between methods. Family colour bars at the left of A and C; family key at the bottom right. Per-embedding values, including the largest ranges, are in Supplementary Tables S9 and S12. Alt text: heat maps, bars and a box plot showing that ARI varies over random starts and R mclust seeds for every method and dataset, while keeping the most likely fit changes ARI only slightly on average.

### Single clustering starts varied more than training seeds of learned methods

In the crossed experiment (315 of 315 training runs finished; Supplementary Table S10), the repeated seeds reproduced the benchmark exactly (189 of 189 runs identical). For each of the four learned methods, the variation over single clustering starts on a fixed embedding was larger than the variation between training seeds (standard deviation 0.039 against 0.023 on average): it was closest for SpaceFlow (0.034 and 0.027) and HiSTaR (0.051 and 0.034), whereas for GraphST (0.030 and 0.015) and STAGATE (0.041 and 0.017) the clustering start dominated. The training-free methods have almost no training-seed variation by design (the seed changes only the randomised PCA; linear diffusion 0.005), so over all nine methods the contrast was larger (0.045 against 0.013; mean range over starts 0.144). Pipelines rarely use a single start. On the same seed-0 embeddings, R mclust with its default initialisation varied over its ten R seeds with a standard deviation of 0.031 (0.028 for the four learned methods), again more than between training seeds on average and for three of the four learned methods (not SpaceFlow: 0.020 against 0.027). Keeping the most likely of 20 starts gave a mean ARI of 0.450 over all methods, against 0.439 for the first start and 0.434 for the mean single start (best of 3: 0.449); relative to the mean single start the gain was +0.035 for HiSTaR, +0.025 for linear diffusion and −0.009 for PCA (Supplementary Table S10). Over all 24 sections the best-likelihood fit was above the mean single start by +0.016 ARI on average, for 11 of 14 methods, and below it for CCST, Spatial-MGCN and DeepST (Figure 2D). The 20-start protocol itself still varied (Additional analyses (ix)): on the 63 embeddings of the crossed design, the best-likelihood fit of 20 starts had a standard deviation of 0.024 ARI on average over 50 random sets of 20 (median 0.021; 0.025 over ten disjoint sets), about half the 0.045 of a single start and below the 0.031 of R mclust’s seeds, but above the training-seed standard deviation of the same method and section for 13 of the 28 embeddings of the four learned methods (43 of 63 over all nine methods, where 21 have a training-seed standard deviation of zero; up to 0.114 for BANKSY (*λ* = 0.8) on STARmap; Supplementary Table S11). For the four learned methods it was 0.018 on average, against 0.023 between their training seeds (HiSTaR 0.023 against 0.034, SpaceFlow 0.013 against 0.027, STAGATE 0.018 against 0.017, GraphST 0.018 against 0.015; Supplementary Tables S10 and S11). Twenty starts therefore halve the clustering noise and bring it to about the size of the training-seed noise, but do not remove it.

### The default fit of R mclust depends on its random seed

For data with more than 2000 observations, R mclust initialises the EM algorithm by hierarchical agglomeration on a random subset of 2000 observations drawn with R’s random number generator, so its default fit depends on the R seed (54). The published pipelines fix this seed (2020 in STAGATE and GraphST, 2023 in SEDR), which makes their result reproducible but tied to an arbitrary choice. Across the 294 embeddings with more than 2000 spots or cells, the ARI range over ten R seeds was 0.11 on average (up to 0.46; Figure 2B), against 0.16 over 20 single starts of the Gaussian mixture on the same embeddings (larger for 192 of them; Supplementary Table S9), and the range exceeded 0.1 for 48% of them; the STARmap sections, with about 1050 cells, were initialised on all cells and did not vary. Linear diffusion and NichePCA had the largest mean seed range of the 14 methods (0.17; Supplementary Table S12). Initialising on all observations makes the fit deterministic, but it remained sensitive to small noise, far below the measurement noise: adding 1% noise changed ARI by 0.08 on average (up to 0.59; on the 18,408-bin Stereo-seq section, where one full-data fit takes about 38 min, only for 3 embeddings). Among embeddings with more than 2000 observations, the full-data fit fell outside the range of the ten seeded fits for 16% (Supplementary Tables S12 and S13).

### Sources of variation and their effect on rankings

Within a section, the clustering protocol accounted for about as much of the variation in ARI as the method (Figure 3A; Supplementary Table S14; Additional analyses (xi)). In the re-clustering records (described with Figure 4 below; 14 methods, 24 sections, four clusterers on unchanged and z-scored embeddings), the clusterer, the scaling and their interactions with the method explained 18% of the variation within sections (95% interval 16% to 28%), against 15% for the method (12% to 27%) and 29% for method × section; half of it was method × clusterer (9%). Without Leiden, which did not always reach *K* clusters, the shares moved by at most 4 points and the method share became the larger one (method 17%, clustering and scaling 14%); for the four learned methods the method share was 4% and the clustering and scaling share 13%. In the crossed design with the Gaussian mixture, single clustering starts explained 35% of the variation within sections and training seeds 6%, against 9% for the method and 50% for method × section (four learned methods: starts 23%, seeds 11%, method 1%). Five of the nine methods are training-free and have almost no seed variation by design, so the learned-method shares are the fairer contrast. These shares rest on seven sections and varied widely between them: fitted to each section alone, the method term (which then includes method × section) explained 14% to 82%. With *k*-means the method share was larger (28%) and the start share smaller (27%). Keeping the best of five starts lowered the start share to 13% (learned methods 9%) and raised the seed share to 10% (18%); the benchmark keeps the best of 20.

**Figure 3.**
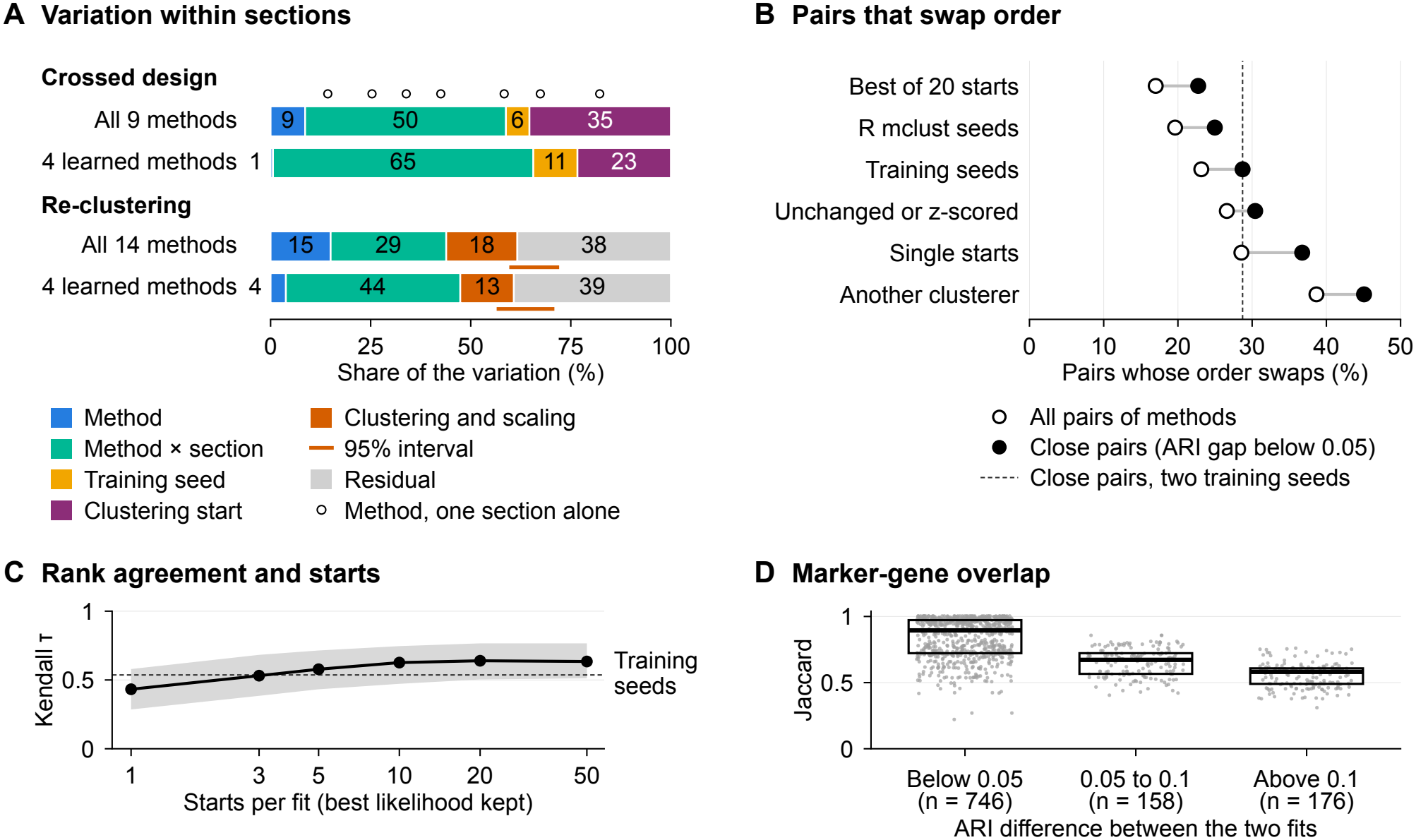
Sources of variation in spatial domain benchmarks. **(A)** Shares of the variation in ARI within sections. Crossed design: all nine methods or the four learned methods, seven sections, five training seeds and 20 single starts of the Gaussian mixture; open circles, the method share when the model is fitted to one section alone (it then includes method *×* section). Re-clustering: the seed-0 embeddings of all 14 methods or of the four learned methods, 24 sections, four clusterers on unchanged and z-scored embeddings; clustering and scaling, the clusterer and scaling terms with their interactions with the method; orange line under the bar, 95% bootstrap interval of that share (seven groups). A number left of a bar is the method share whose segment is too narrow to hold it. **(B)** Share of method pairs whose order within a section is reversed between two repeats that differ in one thing only (crossed design), sorted by the rate over all pairs: open, all pairs; filled, close pairs, whose benchmark gap is under 0.05 ARI; dashed line, two training seeds for the close pairs (each seed with the best of 20 starts, so the line includes the spread of that pick). Training seeds and best of 20 starts keep the best-likelihood fit of 20 starts; another clusterer, the mean over the seven other clusterings; unchanged or z-scored, the mean over the four clusterers. **(C)** Kendall correlation between the orders of the nine methods from two disjoint random sets of starts per embedding, against the number of starts per set (line, mean over 500 draws and the seven sections; band, 95% of draws; dashed line, two training seeds, each with the best of 20 starts). **(D)** Jaccard overlap of the top 50 marker genes of matched domains between two R mclust seeds of one embedding (GraphST and STAGATE, 12 DLPFC sections, 45 pairs of seeds each), by the ARI difference of the two fits (*n*, pairs of fits); boxes, median and interquartile range. Values in Supplementary Tables S14, S15, S16 and S17. Alt text: stacked bars of variance shares, a dot plot of the share of method pairs that swap order by source, a line of rank agreement against the number of starts and a box plot of marker-gene overlap that falls as the ARI difference grows, showing that the clustering step adds about as much variation as the method.

**Figure 4.**
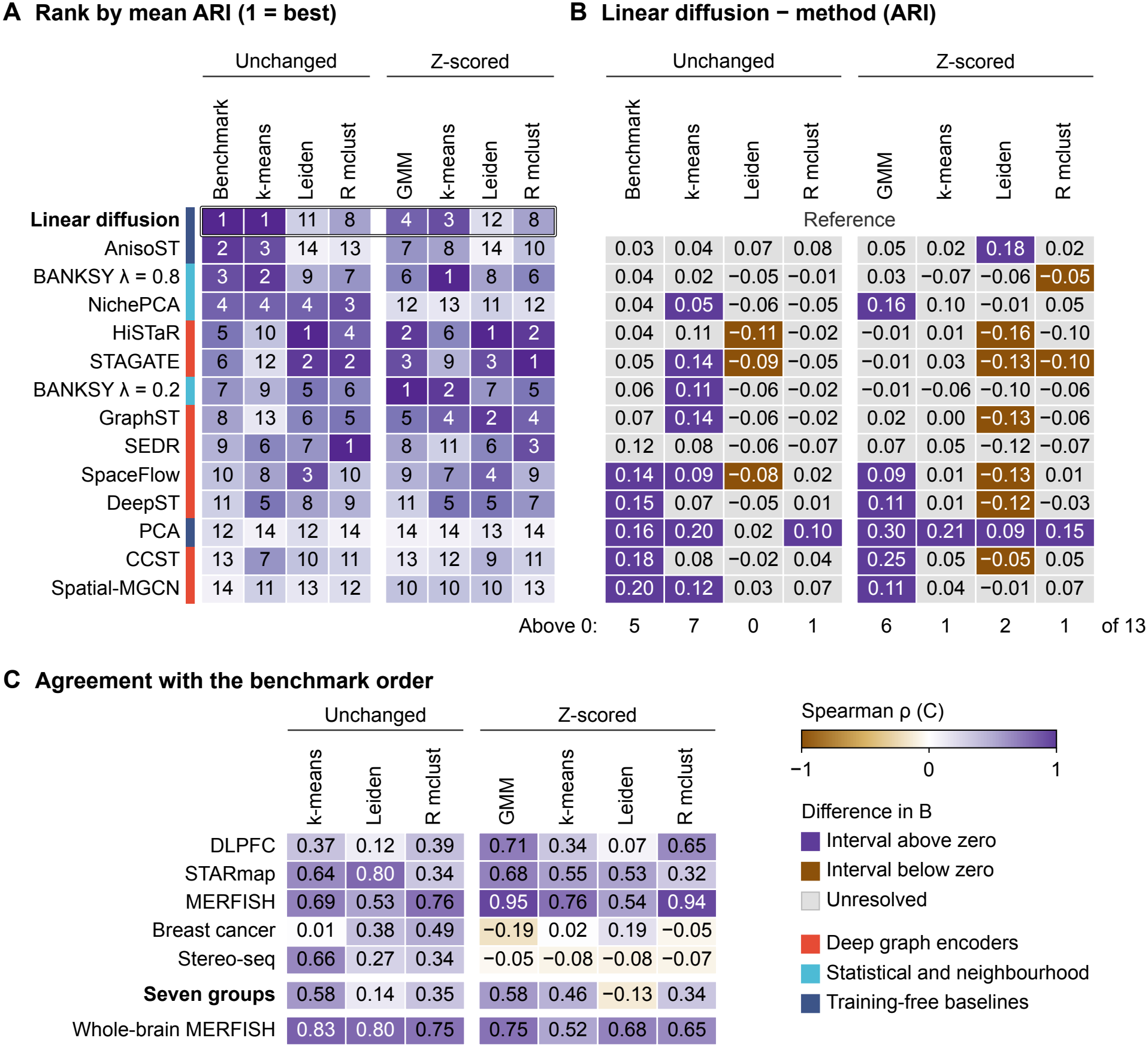
The order of methods depends on the clustering algorithm and on the feature processing before it. The seed-0 embeddings of the 14 methods that output one were re-clustered on all 24 sections (336 embeddings) in two arms. Unchanged: the embedding as output by the method (no centring, scaling or dimension reduction), clustered with *k*-means (50 starts), Leiden at *K* clusters and R mclust (EEE, initialised on all observations). Z-scored: each dimension z-scored and the top 20 principal components kept, clustered with the same three and the Gaussian mixture (GMM, 20 starts). “Benchmark” is the matched clustering of the unchanged embedding used in the rest of the paper. **(A)** Rank of each method by its equal-weight mean ARI over the seven groups (three DLPFC donors, STARmap, MERFISH, breast cancer, Stereo-seq) under each clusterer (1, best; darker, higher); rows in the benchmark order; box, linear diffusion; family colour bars at the left. **(B)** Linear diffusion minus each method under each clusterer (hierarchical bootstrap over the seven groups, 5000 resamples; positive, linear diffusion higher): purple, 95% interval above zero; brown, below zero; light grey, unresolved; bottom row, the number of intervals above zero; these intervals are exploratory and not adjusted for the number of comparisons. **(C)** Spearman correlation of each clusterer’s order with the benchmark order, per dataset (method means over the sections of the dataset), over the seven groups and on the three whole-brain MERFISH sections (the 9 methods with results under every clusterer; R mclust there with its default initialisation); colour bar and keys at the right. Leiden did not reach *K* clusters on 36 unchanged and 25 z-scored embeddings, most of them AnisoST’s. Values in Supplementary Tables S19, S20 and S21. Alt text: heat maps of method ranks, of differences from linear diffusion and of rank correlations with the benchmark order under eight clusterings, showing that the order of methods changes with the clusterer and with z-scoring.

Each of these sources also reversed the order of pairs of methods (Figure 3B; Supplementary Table S15). In the crossed design, two single clustering starts on the same embeddings reversed the order of 29% of the pairs of methods within a section, two R mclust seeds 20% and two independent best-of-20 picks 17%, against 23% for two training seeds. Each training seed was clustered with the best of 20 starts, so this rate includes the 17% that the pick itself causes; with ARI averaged over the 20 starts it was 17%. On the STARmap section mclust uses every cell and its seed has no effect; without that section the R mclust rate was 23%. For close pairs, whose benchmark gap was under 0.05 ARI (90 of 252 pairs), the rates were 37%, 25%, 23% and 29%: a single start reversed 1.28 times as many close pairs as a training seed and an R mclust seed 0.86 times as many. Over these nine methods, five of which are training-free, the clustering step therefore decided the order of close methods about as much as training did. Among the four learned methods alone (42 pairs) training mattered more: two training seeds reversed 31% of the pairs (21% with ARI averaged over the starts), against 24% for two single starts, 19% for two R mclust seeds and 13% for two best-of-20 picks. Replacing the benchmark mixture by another clusterer reversed 39% of the pairs (close pairs 45%), and z-scoring the embedding 27% (30%). Over all 2,184 pairs of the 14 methods on the 24 sections the rates were similar (single start 27%, R mclust seed 18%, another clusterer 38%).

More starts made the order more repeatable, up to a limit (Figure 3C; Supplementary Table S16). The Kendall correlation between the orders of the nine methods from two disjoint sets of starts rose from 0.43 with one start to 0.58 with 5, 0.64 with 20 and 0.63 with 50, against 0.54 between two training seeds, each clustered with the best of 20 starts (0.42 to 0.62 over the ten pairs of seeds). With 5 or more starts, two repeats of the clustering therefore agreed at least as well as two training seeds, and the gain stopped at about ten starts. More starts did not make the order fully repeatable: two sets of 20 starts named the same first method in 53% of draws (two training seeds: 60%).

Two R mclust seeds on one embedding also changed the marker genes of the domains when they changed ARI (Figure 3D; Supplementary Table S17). On the 12 DLPFC sections (GraphST and STAGATE, ten seeds, 1,080 pairs of fits), the two fits of a pair differed in ARI by 0.02 in median (up to 0.27), and the top 50 markers of matched domains overlapped with a median Jaccard index of 0.75 (GraphST 0.79, STAGATE 0.71). The overlap fell as the ARI difference grew: 0.89 for pairs within 0.05 ARI (746 pairs, 69%), 0.67 for 0.05 to 0.1 and 0.58 above 0.1 (176 pairs, 16%; Spearman −0.83 over all pairs, descriptive). The seed of the clustering step therefore changes the genes a user would report for a domain, and ARI differences of this size are not only a matter of scoring. InSTability (22) showed that gene sets from differential expression differ between seeds, with the training and clustering seeds changing together for most methods; here the embedding was fixed and only the clustering seed changed.

### Fit likelihood tracked ARI weakly and mainly on cortex

A natural fix is to run many starts and keep the most likely fit. On the same embedding and model, the best-likelihood fit was above the average single start for 11 of 14 methods (by more than 0.005 ARI for 10) and below it for 3 (Supplementary Table S9). The reason is visible in Figure 2C: over the 14 methods, the median of the per-method median Spearman correlation between likelihood and ARI was 0.23 on DLPFC and 0.42 on STARmap, but −0.12 on MERFISH (negative for 10 of 14 methods), −0.12 on breast cancer and 0.12 on Stereo-seq (Supplementary Table S9). On MERFISH the best-fitting mixture may separate cell types rather than anatomical regions. Better optimisation of the mixture model is therefore not the same as better domains.

### The clustering algorithm and z-scoring each reordered methods

With *k*-means as a second clusterer on the seven sections of the crossed design, the restart variation was smaller but persisted (standard deviation 0.036 against 0.010 between seeds; mean range 0.070–0.164 per dataset, above 0.03 in every dataset), whereas the order of methods did not persist on every dataset, although the first two (BANKSY *λ* = 0.8 and linear diffusion) kept their places: the Spearman correlation between the Gaussian-mixture and *k*-means orderings was 0.87 on STARmap and 0.80 on MERFISH but 0.31 on DLPFC, 0.43 on breast cancer and 0.12 on Stereo-seq (Supplementary Tables S10 and S18); GraphST, whose embedding is designed for an R mclust mixture, fell from 0.443 to 0.328.

To test this on every embedding, we re-clustered the seed-0 embeddings of the 14 methods that output one on all 24 sections (336 embeddings) in two arms (Additional analyses (viii)): the unchanged embedding, as the benchmark mixture sees it, with *k*-means, Leiden and R mclust, so that only the clustering algorithm differed from the benchmark; and the z-scored top 20 principal components with the same three and the Gaussian mixture. The regenerated benchmark clustering reproduced the stored ARI (mean absolute difference 0.000 over 312 embeddings). SEDR’s embeddings had to be regenerated and did not reproduce exactly: their benchmark ARI was within 0.01 of the stored value on 21 of 24 sections and up to 0.071 off on the others (breast cancer, DLPFC 151509 and DLPFC 151670).

On the unchanged embeddings the order of methods changed with the clustering algorithm (Figure 4A): its Spearman correlation with the benchmark order was 0.58 for *k*-means, 0.35 for R mclust and 0.14 for Leiden, all below the 0.8 set in advance for calling the orders unchanged. For reference, two training seeds changed the order of the nine methods of the crossed design over the seven sections less: Spearman 0.88 between seeds 0 and 1, and 0.53 to 0.95 (median 0.84) over the ten pairs of seeds, 4 of which were below 0.8. R mclust fits the same tied-covariance model as the benchmark mixture and differs in how the fit is started (hierarchical agglomeration instead of 20 *k*-means starts) and regularised. The feature processing also changed the orders: for the Gaussian mixture, z-scoring and keeping 20 principal components gave a correlation of 0.58 with the benchmark order, and over the four clusterers the z-scored and unchanged orders of the same clusterer correlated 0.30 to 0.79. On z-scored input the orders correlated −0.13 to 0.58 with the benchmark order, and the clusterers agreed with each other more than on the unchanged embeddings (pairwise 0.33 to 0.78 against −0.25 to 0.74; Supplementary Table S19c). With the Gaussian mixture, z-scoring lowered the PCA-based embeddings most (PCA by 0.19, NichePCA by 0.18, linear diffusion by 0.06) and changed HiSTaR, STAGATE, GraphST and SpaceFlow by 0.014 or less. For embeddings made of principal-component scores (PCA and NichePCA) the dimensions are uncorrelated, so z-scoring gives every dimension the same weight, and the 20 components kept afterwards are close to an arbitrary 20 of the 30 dimensions. Linear diffusion ranked 1 of 14 with the benchmark clustering; on the unchanged embeddings it ranked 1 with *k*-means, 8 with R mclust (where SEDR was first) and 11 with Leiden, and on z-scored input 4, 3, 8 and 12 with the mixture, *k*-means, R mclust and Leiden. Its lead changed with the order (Figure 4B): with the benchmark clustering the interval was above zero for 5 of 13 methods (SpaceFlow, DeepST, PCA, CCST and Spatial-MGCN) and below zero for none; on the unchanged embeddings it was above zero for 7 with *k*-means, 1 with R mclust (PCA) and 0 with Leiden, where 3 were below zero (HiSTaR, STAGATE and SpaceFlow). Leiden did not reach *K* clusters at any resolution on 36 unchanged and 25 z-scored embeddings, 24 and 22 of them AnisoST’s, whose place under Leiden therefore reflects a different number of clusters; the others were one cluster off. Per dataset (Figure 4C), over the seven other clusterings, the order held best on MERFISH (Spearman 0.53 to 0.95) and least on breast cancer (−0.19 to 0.49) and Stereo-seq (−0.08 to 0.66); 20 of the 35 correlations were below 0.5. On the three whole-brain MERFISH sections, linear diffusion ranked 1 to 3 of the 9 methods with results under every clusterer (Spearman 0.52 to 0.83; all values in Supplementary Tables S19, S20 and S21); there, *k*-means (0.83) and Leiden (0.80) on the unchanged embeddings met the 0.8 rule for an unchanged order and R mclust (0.75) did not. Which method looks best therefore depends on the clustering and the feature processing, not only on the embedding.

Replacing each method’s default clustering by matched clustering on all 24 sections (Figure 5A) changed the group-level mean ARI by amounts whose 95% intervals excluded zero for only 1 of 14 methods (GraphST, upwards); the others were unresolved, from upward shifts for HiSTaR, STAGATE and NichePCA to downward shifts for SEDR and CCST (Figure 5B–D). Over sections, 5 of the 14 changes had an unadjusted Wilcoxon *P <* 0.05 and none remained after Holm adjustment (Supplementary Table S22). The main ranking below therefore holds for one clustering model, the one the baselines themselves use. This model also lowered some methods sharply on single datasets (SEDR from 0.593 to 0.236 on STARmap and from 0.406 to 0.167 on MERFISH), so the ranking reflects both the embeddings and how well each suits this clustering.

**Figure 5.**
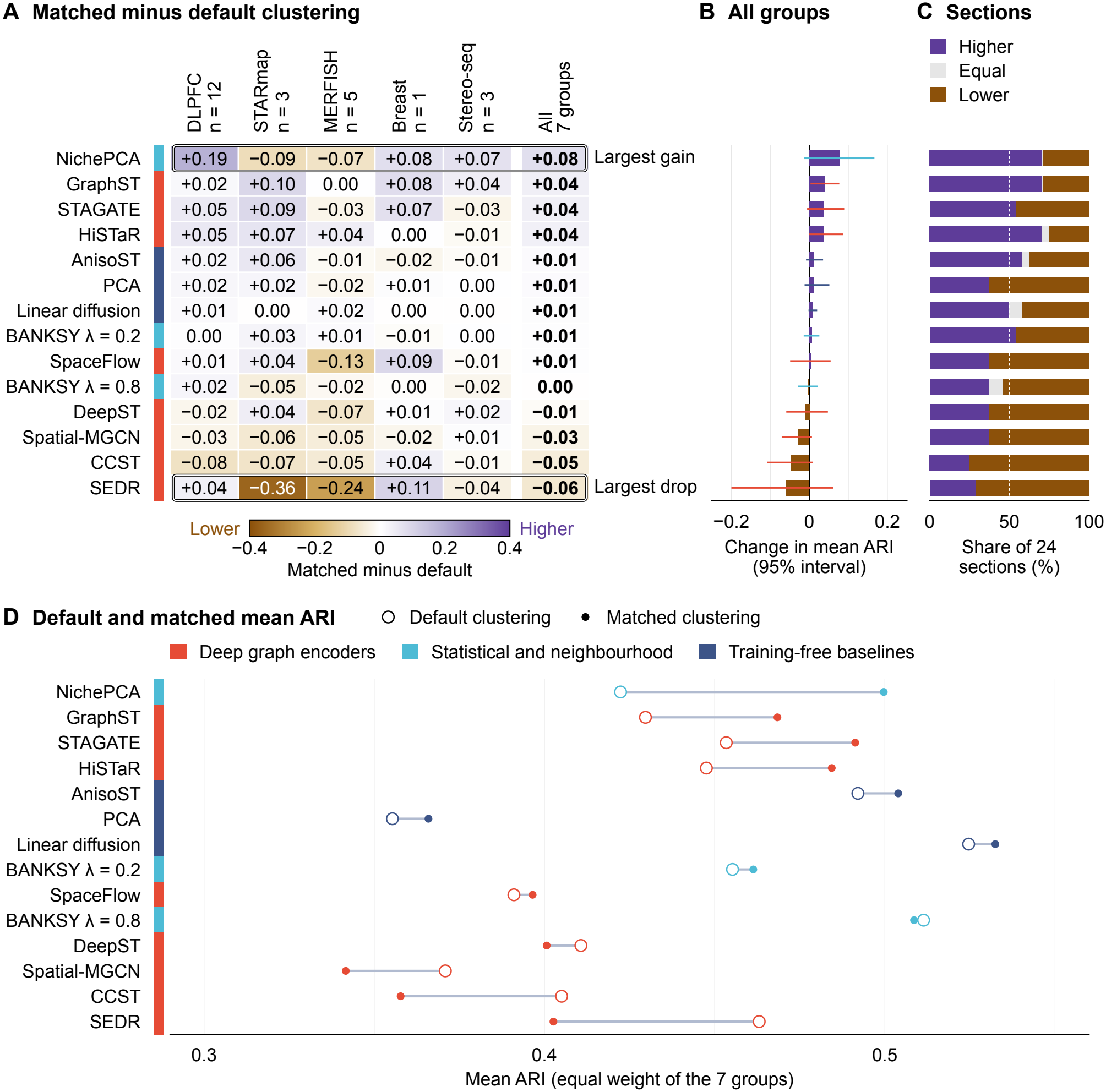
The clustering protocol changes mean ARI. **(A)** Change in mean ARI when each method’s default clustering is replaced by matched clustering (the same 20-start Gaussian mixture on the same embedding), per dataset (means over 12, 3, 5, 1 and 3 sections) and for all data (“All”: the equal-weight mean of the seven donor or study effects); purple, matched higher; brown, matched lower; symmetric scale. **(B)** The “All” change with its 95% hierarchical-bootstrap interval in the family colour (the SEDR interval reaches *−*0.20); an asterisk would mark a Holm-adjusted Wilcoxon *P <* 0.05 over sections, which no method reached. **(C)** Share of the 24 sections in which matched clustering was higher (purple), equal (grey) or lower (brown); dashed line: 50%. **(D)** Mean ARI with the default clustering (ring) and with matched clustering (filled dot, drawn on top), equal-weight mean of the seven donor or study means; the distance between the two is the “All” change of A and B. Rows sorted by the change in B, the same order in all panels; boxes: the largest gain (NichePCA) and the largest drop (SEDR); family colour bars at the left. HiSTaR and BANKSY use a benchmark-assigned 3-start Gaussian mixture as default. Default values come from the published pipelines (DLPFC, STARmap, MERFISH) and from the standardised runner (breast cancer, Stereo-seq). SpaGCN, BASS and BayesSpace cluster internally and are not shown. Default and matched values per dataset are in Supplementary Table S23 and the tests in Supplementary Table S22. Alt text: a heat map, interval bars, stacked shares and a dot plot showing that replacing each method’s default clustering by matched clustering changes mean ARI by 0.1 to 0.36 on single datasets in either direction but by less than 0.08 overall.

### With matched clustering a smoothing baseline was at the top on DLPFC but not on the other datasets

Every method completed every section it applies to (all 24 sections; BayesSpace, the 13 Visium sections), including the 17 jobs that first exceeded the memory cap, so the comparisons below have no missing cells (Supplementary Table S5). With matched clustering, linear diffusion had a mean ARI of 0.558, 0.705 and 0.497 on DLPFC, STARmap and MERFISH, 0.545 on breast cancer and 0.306 on Stereo-seq (Figure 6A; per-dataset values for both protocols in Supplementary Table S23). Among the original entries and both protocols, the highest dataset means were reached by linear diffusion on DLPFC (0.558), BANKSY *λ* = 0.8 on STARmap (0.740), BASS on MERFISH (0.582), BASS on breast cancer (0.624) and SpaGCN on Stereo-seq (0.388). On DLPFC no comparator had a higher mean ARI than linear diffusion with matched clustering, but AnisoST, SEDR and STAGATE were within 0.01 (0.551, 0.551 and 0.548 against 0.558), and with the seven other clusterings linear diffusion ranked fourth to thirteenth on DLPFC (Supplementary Table S20); in contrast 13 of 16 comparators were ahead on breast cancer and 11 of 15 on Stereo-seq (some by less than 0.01), and BASS was ahead on STARmap and MERFISH. On breast cancer and Stereo-seq the methods were close to each other, and PCA without any smoothing was also ahead of linear diffusion (0.562 against 0.545 on breast cancer, 0.349 against 0.306 on Stereo-seq): smoothing with the settings fixed on DLPFC did not help on these two datasets, where counts per observation are higher (median about 21,000 on breast cancer and 7100 to 14,000 on Stereo-seq, against 2000 to 5300 on DLPFC; Supplementary Table S2). Thinning these sections to 300 counts per spot made smoothing help (see Discussion and Supplementary Table S24).

**Figure 6.**
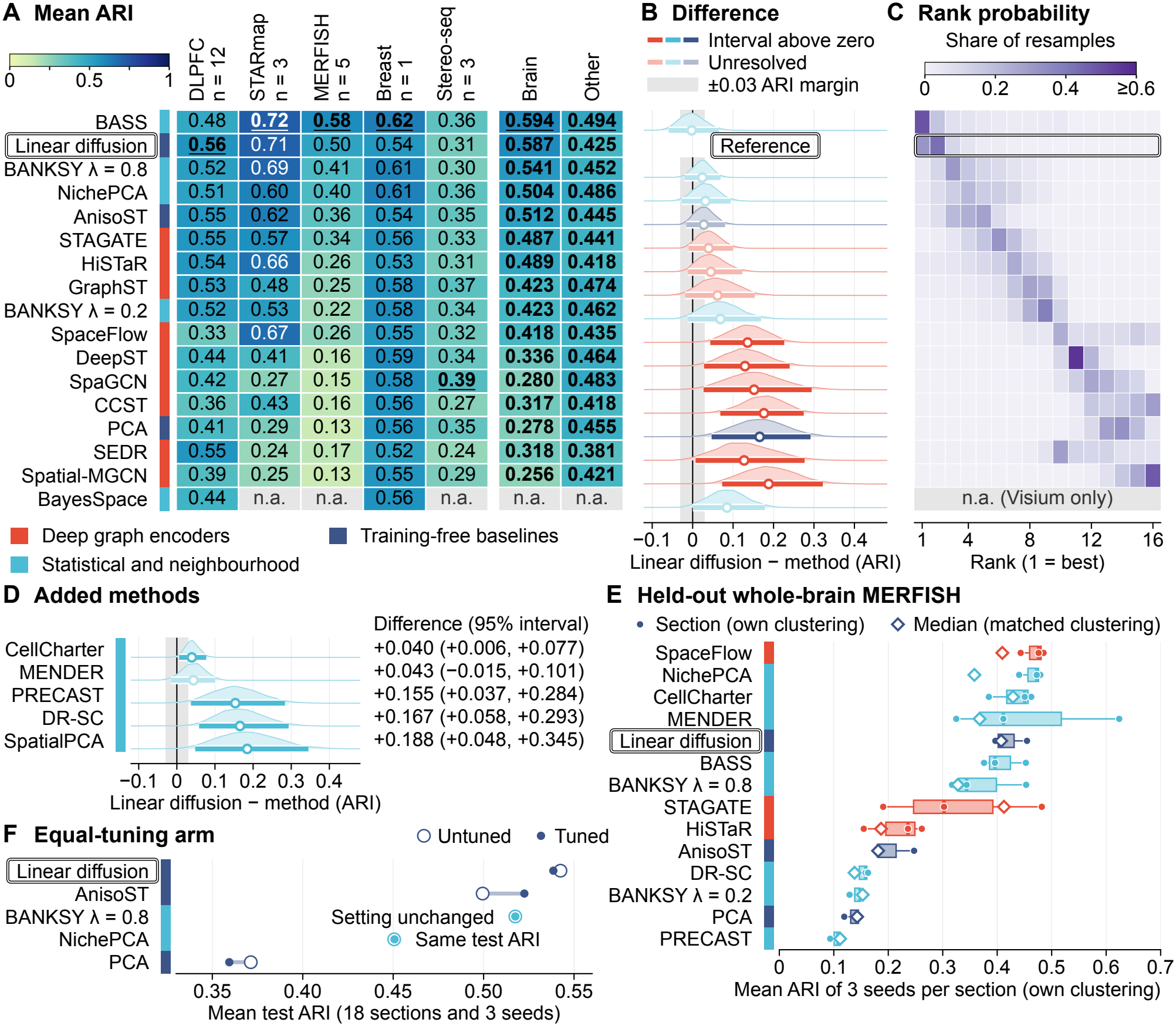
Accuracy. **(A–D)** Matched clustering (every embedding clustered with the same 20-start Gaussian mixture; SpaGCN, BASS and BayesSpace use their internal clustering); *n* = 24 sections (12 DLPFC, 3 STARmap, 5 MERFISH, 1 breast cancer, 3 Stereo-seq); values are means over seeds. STARmap: mouse medial prefrontal cortex; MERFISH: mouse hypothalamus; Stereo-seq: mouse embryo. Linear diffusion, the reference, is boxed in every panel. **(A)** Mean ARI per dataset (column headers: number of sections; two decimals) and its plain mean over the three brain datasets and over breast cancer and Stereo-seq (bold; three decimals); bold and underlined, the highest value in each column (no other value ties with it at the shown precision); n.a., not run (BayesSpace needs a spot lattice; its Stereo-seq analysis is reported separately); rows ordered by the mean over datasets, BayesSpace (Visium only) last; family colour bar at the left; values rounded half up from four decimals. **(B)** Linear diffusion minus each method: density of the 5000 hierarchical-bootstrap differences over 7 groups (three DLPFC donors, STARmap, MERFISH, breast cancer, Stereo-seq; five of the seven are brain tissue) with the median (white dot) and 95% interval (bar in the family colour: interval above zero; in a 40% tint of it: unresolved). BayesSpace (four groups, lower limit +0.0005) is drawn as unresolved. Grey band: equivalence margin of *±*0.03 ARI. BANKSY was run with two *λ* values, so the 17 rows are 16 comparators and the reference. Per-dataset differences are in Supplementary Table S25. **(C)** Share of the bootstrap resamples in which each method had each rank (16 methods ranked on all 24 sections; BayesSpace, Visium only, is not ranked); the first column is the probability of ranking first (all values in Supplementary Table S28). **(D)** The same difference for the five added methods with matched clustering, on the same 24 sections and with the same reference and bootstrap (three seeds per section; two on one STARmap section for DR-SC); estimate and 95% interval at the right. With each method’s own clustering the differences for CellCharter and MENDER were larger (Supplementary Tables S38 and S39). **(E)** Held-out whole-brain MERFISH (Allen Brain Cell Atlas, Zhuang-ABCA-1, sections ABCA1-066, -085 and -103 of one mouse; CCF divisions as labels): ARI per section with each method’s own clustering, mean over three seeds (two for BASS on one section); box, median and interquartile range of the three sections; whiskers, range; rows ordered by median; open diamond, median with matched clustering (none for BASS, which outputs no embedding; identical for linear diffusion, AnisoST and PCA, whose own clustering is the matched one). The 14 methods with results on all three sections are shown (others, per-section values and completion: Supplementary Tables S40–S42). **(F)** Equal-tuning arm (Table 1): test ARI on the 18 test sections (seeds 0–2, equal weight per donor or study) with the starting setting (ring) and the setting chosen on the development sections (filled dot, drawn on top); BANKSY *λ* = 0.8 kept its setting, and NichePCA’s tuned setting gave the same test ARI. Linear diffusion was chosen as the reference after seeing the means, so these comparisons are exploratory. Alt text: a heat map of mean ARI, bootstrap densities of differences from linear diffusion, a heat map of rank probabilities, box plots on three held-out whole-brain sections and a dumbbell plot of equal tuning, in which BASS and linear diffusion most often rank first and linear diffusion is fifth of 14 on the held-out sections.

Over all groups, the 95% interval of the difference was above zero for 8 of 16 comparators (Figure 6B; Supplementary Table S25): BayesSpace, SEDR, DeepST, SpaceFlow, SpaGCN, PCA, CCST and Spatial-MGCN. One of these, BayesSpace, was run on 4 groups only and its lower limit was +0.0005, so we regard it as unresolved: 7 of 16 comparisons had percentile intervals above zero (such intervals are too narrow with seven groups) and 9 were unresolved (BayesSpace, BASS, BANKSY *λ* = 0.8, AnisoST, NichePCA, STAGATE, HiSTaR, GraphST and BANKSY *λ* = 0.2; for example BASS Δ −0.002, 95% interval −0.059 to +0.065, and BANKSY *λ* = 0.8 +0.024, −0.020 to +0.069), and no comparator was equivalent to the baseline within ±0.03 ARI. With the exact sign-flip test over the seven groups, 2 comparisons (CCST and Spatial-MGCN) had an unadjusted *P* of 0.031 and none remained significant after Holm adjustment (smallest adjusted *P* 0.50; with seven groups the smallest attainable adjusted *P* is 0.25, so no comparison could pass this test, and its result is not evidence that the methods perform alike; Supplementary Table S26).

The 20-start selection itself favours the reference: relative to the mean single start it raised linear diffusion by 0.052 and lowered CCST by 0.052, Spatial-MGCN by 0.014 and DeepST by 0.012 (Supplementary Table S9), so part of the baseline’s lead over these methods comes from the selection rule. The between-group standard deviation of the differences was 0.12 (median over comparisons), so with 7 groups the unadjusted exact test (under a normal model of the group differences) reaches 80% power only for differences of about 0.17 ARI; the 0.03 to 0.05 gains usually reported would need about 47 to 130 independent datasets or donors to show. Because the reference was chosen after the means were inspected, these comparisons are exploratory.

The overall picture depends on the DLPFC donors. Leaving out one of the other datasets at a time, the baseline’s interval was above zero for 5 to 7 of the 16 comparators (without STARmap 5, MERFISH 5, breast cancer 7 and Stereo-seq 6; Supplementary Table S27). Leaving out all twelve DLPFC sections (four groups), 2 comparisons had an interval above zero and 1 an interval below zero: BASS was ahead in all 4 remaining groups (−0.058, 95% interval −0.093 to −0.023; exact *P* = 0.125, the smallest possible with four groups). Weighting the five datasets equally, 4 of 16 comparisons had an interval above zero and 12 were unresolved, and BASS was ahead (linear diffusion minus BASS −0.032, 95% interval −0.082 to +0.027; Supplementary Table S26). Ranked on all 24 sections (rank frequencies are conditional on the datasets and methods included), BASS was first in 0.49 of the bootstrap resamples and linear diffusion in 0.32 (Figure 6C), and no other method in more than 0.04; this order reversed when every dataset was taken from the standardised runner (0.41 and 0.49; Supplementary Tables S28 and S29). With each method’s default clustering 11 of 16 comparisons had an interval above zero and 5 were unresolved (Supplementary Table S30). Without the six development sections, 6 of 16 comparisons with matched clustering had an interval above zero (SEDR became unresolved) and 9 of 16 with each method’s default clustering (HiSTaR and NichePCA became unresolved); no comparison gained an interval above zero (columns ‘Without dev. sections’ of Supplementary Tables S25 and S30).

Leaving out the datasets whose labels were drawn by a benchmarked method’s authors or made by clustering (STARmap and MERFISH, drawn by the BASS authors, and Stereo-seq; DLPFC and breast cancer remain, although the breast labels were drawn from histology by the SEDR authors), 5 of 16 comparisons had an interval above zero (SpaceFlow, CCST, Spatial-MGCN, PCA, SpaGCN) and 11 were unresolved (Supplementary Table S31). Restricted to the three brain datasets, 9 of 16 had an interval above zero and 7 were unresolved (Supplementary Table S32). Excluding the MOSTA Cavity bins from scoring (seed-0 reruns of the original methods, 45 predictions; SEDR failed on these sections) raised ARI by +0.041 on average and changed the order of methods (Spearman 0.74 between the two orders; Supplementary Table S33); linear diffusion rose from 0.297 to 0.347 but fell from rank 11 to 14 of 15. BayesSpace, not run on Stereo-seq in the main benchmark, completed 2 of the 3 Stereo-seq sections with its square-lattice setting (on E10.5 E1S1, the largest section, every seed exceeded the 30 GB cap); on those two sections its mean ARI was 0.362, rank 3 of 17 configurations (SpaGCN 0.378; seed standard deviation 0.001), while linear diffusion was 16th (0.277), below PCA (0.347; Supplementary Table S34). The breast cancer annotation has 20 regions of four histological classes; scored against the four classes with *K* = 4, every method with an embedding reached a low ARI (0.04–0.31; 10 of 14 between 0.18 and 0.21) and the order changed (NichePCA and SpaceFlow highest; linear diffusion 0.19; Supplementary Table S35). Example partitions are shown in Figure 7A and, for breast cancer and Stereo-seq, in Supplementary Figure S3.

**Figure 7.**
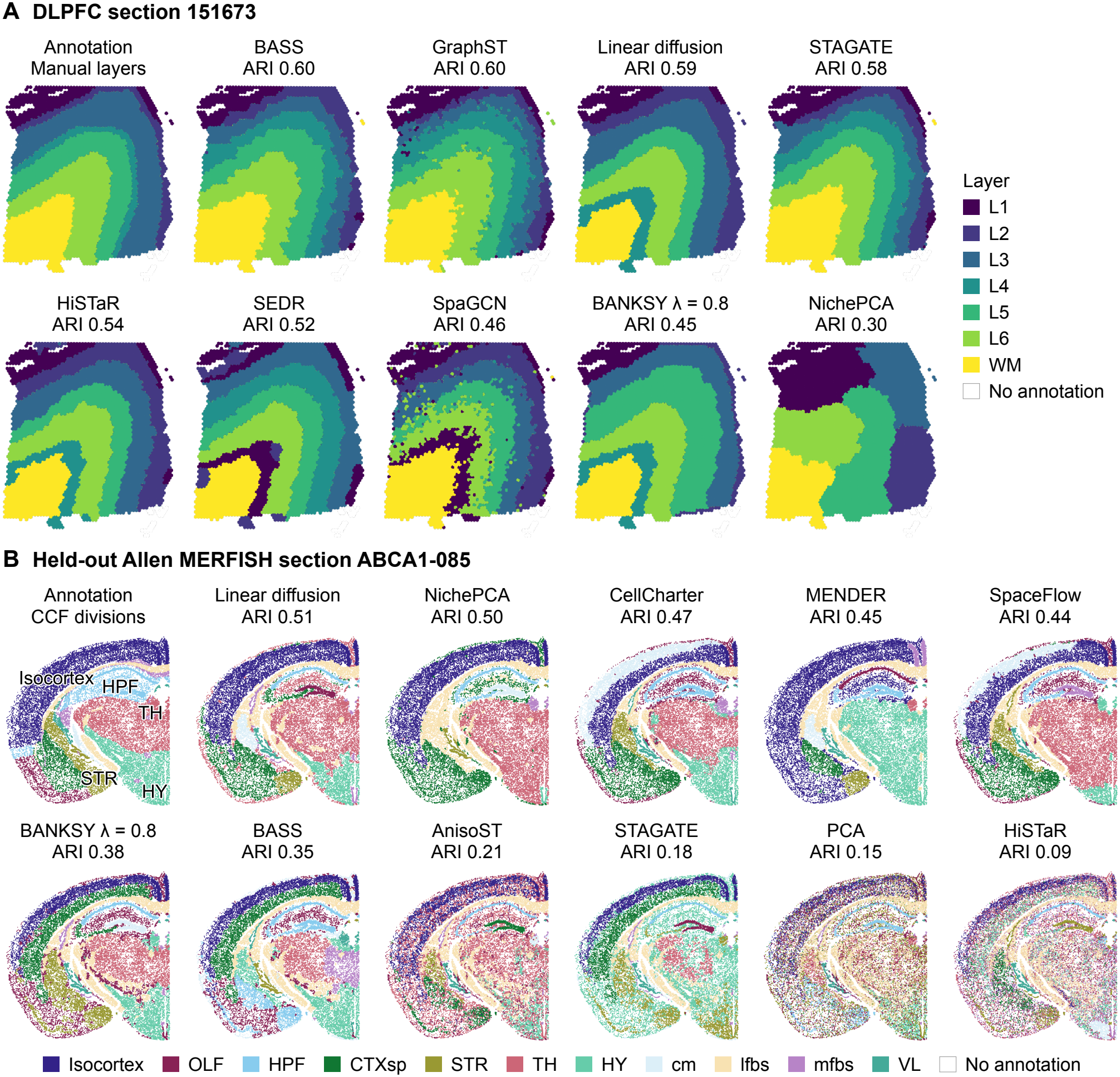
Domains found by the methods on two sections, ordered by section-level ARI (seed 0; default clustering, that is, each method’s own pipeline; the primary analysis uses matched clustering). Predicted clusters were matched one to one to the annotated domains with the Hungarian algorithm for display only, so a colour means the matched domain; ARI under each method name. Spots and cells without annotation are white in every map (key: No annotation, white with a grey outline). **(A)** DLPFC section 151673 (donor 3, not used for development; standardised runner; GraphST without label refinement): the manual annotation and nine of the 16 methods, chosen to span the accuracy range; layers in the viridis layer palette. **(B)** The held-out Allen MERFISH section ABCA1-085 (the middle of the three sections chosen by the fixed anterior–posterior rule) with the CCF divisions as annotation (labels on the five largest) and eleven of the methods with results on it, including MENDER and CellCharter. The released Zhuang-ABCA-1 sections cover one hemisphere, so the straight right edge of each map is the midline. Linear diffusion is first on this section, whereas over the three sections it ranked fifth (Supplementary Table S40). CTXsp, cortical subplate; HPF, hippocampal formation; HY, hypothalamus; OLF, olfactory areas; STR, striatum; TH, thalamus; VL, lateral ventricle; cm, cranial nerves; lfbs, lateral forebrain bundle system; mfbs, medial forebrain bundle system (fibre tracts; cm and lfbs in light tints). Where each partition disagrees with the annotation is shown in Supplementary Figure S6; maps for breast cancer and Stereo-seq are in Supplementary Figure S3. Alt text: two grids of tissue maps, for a DLPFC section and for one hemisphere of a whole-brain MERFISH section, each starting with the annotation and followed by the domains of each method ordered by ARI.

### Smoothing helped away from domain boundaries and failed on small simulated domains

Scoring each annotated spot or cell as correct when its cluster maps to its domain under a one-to-one matching, and comparing linear diffusion with PCA on all 24 sections (three seeds; Supplementary Table S36), the gain of diffusion was small next to annotation boundaries (+0.016 accuracy for spots one spacing from another domain, equal-weight mean of the seven groups) and grew with the distance from the boundary (+0.071 at two spacings, +0.123 at three to four, +0.139 at five to eight and +0.170 beyond eight). In the breast cancer section and the Stereo-seq sections the gain was close to zero or negative at every distance (beyond eight spacings +0.000 and −0.015). In physical units (Visium, MERFISH and Stereo-seq, 6 groups; Additional analyses (vi); Supplementary Table S37) the gain was +0.042 within 100 µm of a boundary, +0.088 at 100–250 µm, +0.148 at 250–500 µm and +0.212 beyond 500 µm. By the area of the annotated domain, however, the gain was largest for the smallest domains in each of the 5 groups with domains in more than one size class (group means +0.325 below 0.1 mm^2^, in 2 groups, +0.219 at 0.1–0.5 mm^2^, +0.150 at 0.5–2 mm^2^ and +0.018 above 2 mm^2^), and it was negative for the largest domains of the breast cancer section (−0.126) and the Stereo-seq sections (−0.068); domain prevalence showed no consistent pattern (+0.142 for domains with less than 5% of the spots, in the 5 groups that have them, against +0.107 for domains above 20%). These are descriptive, the size classes are unevenly filled across datasets, and distance from a boundary and domain size are not separated by this analysis. The six-nearest-neighbour graph spans about one spot spacing on Visium (median 101 µm), about 32 µm on MERFISH and 35 µm on Stereo-seq, and ten smoothing steps reach further. The edge-preserving variant AnisoST did not improve on linear diffusion overall (MERFISH: 0.363 vs 0.497), although on DLPFC it was more accurate on spots at layer boundaries (by +0.025 on average; +0.031, +0.026 and +0.017 in the three donors, descriptive with three groups; Supplementary Figure S4). A possible reason is that at single-cell resolution neighbouring cells often differ by cell type, so an edge-preserving rule may block the smoothing needed to reveal regions.

In a simulation built from one development section (Supplementary Note 6; values in Supplementary Table S43), linear diffusion recovered wide layered bands almost perfectly (ARI 0.996 against 0.865 for PCA; Supplementary Figure S5A) but fell below PCA on random blocks of side 3 (0.301 against 0.869; Supplementary Figure S5B and C), whereas AnisoST, HiSTaR and four of seven slower methods stayed accurate on these blocks (Supplementary Figure S5B and D). The simulation illustrates a fixed smoothing scale rather than tissue biology, and it does not separate domain size from domain geometry.

### Four methods had higher means than the baseline on whole-brain MERFISH sections with their own clustering

Six added methods were run (five on every dataset, and Novae, zero-shot, on 19 sections); none of their 515 finished runs collapsed to one or two clusters (at least four among labelled cells), although SpatialPCA’s own quality filter left up to 92% of BaristaSeq cells without a label, scored as wrong (Additional analyses (vii); Supplementary Table S44). On the 24 original sections, each with its own clustering, the five added methods that ran on every dataset had lower mean ARI than linear diffusion: CellCharter by +0.094 ARI (95% interval +0.044 to +0.143), MENDER by +0.124 (+0.073 to +0.180), DR-SC by +0.148 (+0.054 to +0.250), PRECAST by +0.159 (+0.043 to +0.279) and SpatialPCA by +0.208 (+0.092 to +0.339; Supplementary Table S38). With matched clustering (Figure 6D; Supplementary Table S39) the gaps to CellCharter (+0.040, +0.006 to +0.077) and MENDER (+0.043, −0.015 to +0.101) were less than half as large, and MENDER could no longer be separated from linear diffusion; DR-SC (+0.167), PRECAST (+0.155) and SpatialPCA (+0.188) stayed below it with intervals above zero. With their own clustering, for CellCharter and MENDER most of that gap came from DLPFC (CellCharter 0.419 and MENDER 0.389 against 0.569 for linear diffusion in the same runner); CellCharter and MENDER were the closest on the single-cell brain data (STARmap 0.622 and 0.645, MERFISH 0.408 and 0.477).

SpatialPCA was the closest on DLPFC (0.505) but low on the targeted-panel and Stereo-seq data (STARmap 0.219, MERFISH 0.128); there its largest cluster held a median of 58% of the MERFISH cells and 46% of the Stereo-seq bins (32% on DLPFC). Because we ran it with its DLPFC tutorial settings everywhere and its kernel bandwidth depends on the coordinate scale, its low values outside Visium may reflect a setting that did not transfer, and we do not interpret the baseline’s lead over SpatialPCA there; its interval in Supplementary Table S38 should be read the same way. Zero-shot Novae completed 19 sections in 6 groups (it failed on the MERFISH sections); paired on those sections, linear diffusion was ahead by +0.349 (+0.252 to +0.421). Multi-sample BASS, which pools the sections of a donor or animal and so uses more data per fit, was more accurate than single-section BASS run through the same standardised runner on DLPFC (0.556 against 0.490) and MERFISH (0.624 against 0.561; single-section BASS in its published pipeline, the protocol of the main comparison, reached 0.582 on MERFISH, Supplementary Table S8) and could not be separated from linear diffusion (−0.022, −0.098 to +0.048, four groups); on DLPFC the records of two sections of donor Br5595 for seed 2 were stopped by the server’s memory guard (peak 7.7 GB, below the cap) and failed again on repeat, so the DLPFC mean uses the other 34 of 36 section and seed results.

On the three held-out Allen MERFISH sections (CCF divisions as labels), 99 of 144 jobs of the original methods finished (Supplementary Table S40). Four methods had higher mean ARI than linear diffusion (SpaceFlow 0.468, NichePCA 0.464, MENDER 0.453 and CellCharter 0.433, against 0.420); the gaps were small and no interval is possible with one animal. These are the methods’ own clustering steps: with matched clustering (means over the three sections; Figure 6E shows medians) SpaceFlow (0.394), NichePCA (0.336) and MENDER (0.373) fell below linear diffusion (0.420), which ranked 3 of 13, within 0.013 of CellCharter (0.433) and STAGATE (0.422; per-section values in Supplementary Table S41). CellCharter’s own and matched means agree only after rounding (0.4325 and 0.4327); each of its 9 runs gave a different ARI under the two clusterings. With their own clustering the other methods were behind it: BASS (0.408), BANKSY *λ* = 0.8 (0.371), STAGATE (0.325), HiSTaR (0.218), AnisoST (0.203) and PCA (0.137; 14 methods with results on all three sections, completion by method and seed in Supplementary Table S42). On the middle section linear diffusion had the highest ARI, followed closely by NichePCA, CellCharter and MENDER (Figure 7B). The ranking is among methods that ran on CPU within 30 GB: GraphST (8 of 9 jobs) and Spatial-MGCN (9 of 9) exceeded the cap, as did 3 of 9 DeepST jobs; SEDR (an error in its R mclust call) and SpaGCN (its length-scale search did not converge on these coordinates) failed on every job; and 7 jobs (DeepST 3, CCST 3, BASS 1) were stopped by the server and failed again on every repeat. The methods with higher means aggregate neighbourhood composition (NichePCA, MENDER, CellCharter) or learn with spatial regularisation (SpaceFlow). We hypothesise that on single-cell data regions are defined partly by cell composition, which plain smoothing of expression does not capture. On the osmFISH and BaristaSeq sections, whose label origin is not documented in the release we used, results are given in Supplementary Table S45 without interpretation; there SpatialPCA’s own quality filter left 73–92% of the BaristaSeq cells without a label (scored as wrong), which we regard as a failed run rather than a result.

### Equal tuning left linear diffusion first among training-free methods

When each training-free method chose one of ten settings on the development sections (Table 1), linear diffusion chose 15 instead of 30 principal components, AnisoST a larger neighbourhood and more steps, NichePCA four instead of six neighbours, PCA 50 components, and BANKSY kept its benchmark setting. The baseline’s starting setting had already been chosen on DLPFC donor 1, four of the six development sections, whereas the others started from the documented benchmark settings. On the 18 test sections the tuned settings changed accuracy little (tuning gain of linear diffusion −0.004, 95% interval −0.020 to +0.013; AnisoST +0.023; NichePCA 0.000; Figure 6F): gains seen on the development sections did not carry over to the test sections, which is expected when clustering starts alone vary by 0.045 ARI. Tuned linear diffusion ranked first by point estimate (0.539), followed by AnisoST (0.523), BANKSY (0.518), NichePCA (0.451) and PCA (0.359); AnisoST and BANKSY swapped places 2 and 3 relative to the untuned settings. Tuned linear diffusion was ahead of tuned PCA (+0.179, +0.053 to +0.314) and could not be separated from tuned AnisoST (+0.016, −0.017 to +0.059), BANKSY (+0.021, −0.028 to +0.070) or NichePCA (+0.088, −0.001 to +0.182). The STARmap and MERFISH test sections share their study with a development section. The deep and Bayesian methods were not tuned, so every comparison with them in this paper is at the documented benchmark settings.

**Table 1.** Equal-tuning arm: ten settings per method on the six development sections (seed 0); score = mean over the three development datasets of the per-dataset mean ARI. The starting setting of linear diffusion had been chosen on DLPFC donor 1 (four of the six development sections); the other methods started from the documented benchmark settings. Test columns: the same 18 test sections and seeds 0–2 for both arms, equal weight per donor or study; gain = tuned minus untuned; last column: tuned linear diffusion minus the tuned method; 95% intervals from the hierarchical bootstrap; bold: interval excludes zero. DLPFC donors Br5595 and Br8100 are separate donors, but the STARmap and MERFISH test sections share their study with a development section.

| Method | Dev. score<br>untuned → tuned | Test ARI<br>untuned | Test ARI<br>tuned | Gain<br>(95% interval) | Linear diffusion − method<br>(95% interval) |
|---|---|---|---|---|---|
| Linear diffusion | 0.590 → 0.618 | 0.542 | 0.539 | −0.004 (−0.020, +0.013) | reference |
| AnisoST | 0.492 → 0.502 | 0.499 | 0.523 | +0.023 (−0.007, +0.055) | +0.016 (−0.017, +0.059) |
| BANKSY *λ* = 0.8 | 0.561 → 0.561 | 0.518 | 0.518 | unchanged setting | +0.021 (−0.028, +0.070) |
| NichePCA | 0.419 → 0.500 | 0.451 | 0.451 | 0.000 (−0.057, +0.054) | +0.088 (−0.001, +0.182) |
| PCA | 0.249 → 0.257 | 0.371 | 0.359 | −0.012 (−0.033, +0.006) | **+0.179 (+0.053, +0.314)** |

### Released code of one method selects the reported epoch using the labels

Spatial-MGCN’s released test scripts (repository commit cf4412d: `DLPFC_test.py`, line 125, and `HBC_test.py, line 123`) compute ARI against the annotation at every training epoch and keep the best epoch for reporting. Applying the same selection rule in our benchmark runs (seed 0, 20 sections; the run set of Supplementary Table S46), this label-selected epoch had a mean ARI of 0.551 on DLPFC, 0.687 on STARmap and 0.221 on MERFISH, against 0.418, 0.303 and 0.182 for the final epoch used in our benchmark, an inflation of 0.13 on DLPFC, the dataset the released scripts target. Applying the same rule ourselves to STARmap and MERFISH, where no released script exists, gave 0.38 and 0.04; the mean over the 20 sections was 0.147 (Supplementary Table S46). Recording ARI after every epoch (rerun with the unchanged adapter, which reproduced the stored final-epoch and label-selected ARI on all 21 sections; Supplementary Table S47 and Supplementary Figure S7) showed that ARI mostly peaked early and then declined: the selected epoch was epoch 0, the embedding of the untrained network, on two of the three STARmap sections (range 0–4), had a median of 6 on MERFISH (5–50) and 29.5 on DLPFC (7–196) of 201 epochs, and with the *k*-means seed fixed, ARI still varied between neighbouring late epochs (standard deviation 0.016 over the last 50 epochs). The maximum over epochs therefore selects mostly early, unconverged states and favourable clustering noise. We do not know whether the published numbers were obtained with these scripts; we report what the released code does. Selecting a run, epoch or seed by agreement with the labels is a form of label leakage: on DLPFC it makes the method look competitive with the training-free baselines (0.551 against 0.558) when its label-free result is not. On the breast cancer section the inflation was smaller (0.03 ARI over 3 seeds); these runs used the DLPFC configuration, as on every dataset, not the tuned configuration the repository provides for this section, which can carry its own label influence. With three label-free stopping rules, in a separate set of runs that recorded every rule from the same training run (23 sections: all 24 except Stereo-seq E10.5 E1S1, where all three seeds were stopped by the server’s memory guard at 5 to 21 GB, below the 30 GB cap, and failed again on repeat; three seeds; the embeddings of all three rules clustered with the same *k*-means seed and ten starts, so that clustering randomness is shared between rules), Spatial-MGCN reached 0.343 with its default epoch, 0.340 with a loss-plateau rule and 0.327 at the final epoch, against 0.471 with the label-selected epoch of these runs (not the seed-0 benchmark runs above): no label-free rule recovers the reported accuracy (plateau minus default −0.003, 95% interval −0.014 to +0.008; Supplementary Table S48). An automated screen of the released repositories (11 benchmarked methods and three further spatial methods) for other patterns of label use, with every candidate line read by hand, is reported in Supplementary Table S49 and Supplementary Note 7.

The official HiSTaR code, run with its published defaults (12 DLPFC sections, three seeds), gave a median ARI of 0.519 against a reported 0.65 (10), and our port used in the benchmark agreed with it (median 0.485; Supplementary Note 8 and Supplementary Tables S50 and S51). These numbers document what the released code and its defaults give, not a judgement of the method.

### Number of domains and cost

Every method was given the annotated number of domains *K*. Changing *K* by one changed ARI by 0.06 on average per section in absolute value; in the direction that lowered ARI the mean drop was 0.09 (up to 0.49; per-method means in Supplementary Table S52). BIC (55), tested within an annotation-centred window (*K* ±2 around the annotated number), did not provide a usable choice: it selected the largest value for 329 of 336 embeddings. At that choice the ranking of methods was largely preserved (Spearman *ρ* = 0.91 between method means), but BANKSY *λ* = 0.8 and NichePCA moved ahead of linear diffusion (0.462, rank 3), so every ranking in this study needs the annotated *K*. Seed-to-seed variability differed between methods: HiSTaR’s standard deviation of ARI was 0.047 on DLPFC and 0.180 on STARmap, against 0.012–0.054 for the training-free baselines (Supplementary Table S53). The median time per job on one CPU thread ranged from under 30 s for the baselines and BANKSY to about 46 min for CCST, and CCST took more than 5 h on the largest Stereo-seq section (Supplementary Table S54).

On that section BASS, GraphST, NichePCA, Spatial-MGCN and DeepST needed about 12 to 28 GB of RAM (BASS 22, NichePCA 20, GraphST 11.8, Spatial-MGCN 27, DeepST 28 GB; measured on the larger server, where DeepST and NichePCA used several cores); on the benchmark machine these jobs exceeded the 12 GB cap or, for GraphST, left less than 0.8 GB of system memory and were stopped by the guard (Supplementary Note 3). GraphST, Spatial-MGCN and DeepST build dense graphs or matrices over all bins; for NichePCA the demand follows from its default workflow, which also has a sparse option that we did not use.

## Discussion

The clearest result of this study concerns the clustering step. Within a section, the clustering algorithm and scaling explained about as much of the variation in ARI as the method (18% against 15%, and 14% against 17% without Leiden), and the largest single term was method × section (29%). On fixed embeddings two single clustering starts reversed the order of 29% of method pairs and two R mclust seeds 20%, against 23% for two training seeds that were each clustered with the best of 20 starts. Among the four learned methods the training seed was the larger source (31%, against 24% and 19%), so both seeds have to be reported. On 336 fixed embeddings, single-start refits of the same Gaussian mixture spanned 0.16 ARI on average and up to 0.60; in a crossed design on seven sections, for each of the four learned methods tested, the variation over single starts exceeded the variation between training seeds, and the variation of R mclust over its random seeds did so for three of the four; and when every embedding was re-clustered in seven other ways, the order of methods changed both on the unchanged embeddings (Spearman correlation with the benchmark order 0.14 to 0.58) and after z-scoring (−0.13 to 0.58), and the baseline ranked anywhere from first to twelfth. With 20 starts the clustering spread fell to about the training-seed spread of the learned methods (0.018 against 0.023). When all embeddings were clustered in the same way, the exact test had too few groups to pass Holm adjustment; percentile intervals, too narrow with seven groups, were above zero for 7 of 16 comparators, and no method could be shown equivalent. BASS ranked first more often (0.49 against 0.32) in the primary analysis; the order reversed in the runner sensitivity analysis and the intervals overlap. The baseline’s first place came from DLPFC, where it led by under 0.01 ARI with one clustering model: on breast cancer and mouse embryo the baseline was slightly behind most methods, including PCA without smoothing, and without DLPFC BASS was ahead in every remaining group. Reproducibility was limited both by the clustering step and by choices in released code, including selecting a reported epoch with the labels.

The six added methods, the held-out sections and equal tuning narrowed this picture. Five added methods had lower mean ARI than the baseline on the original sections, each with its own clustering. For CellCharter and MENDER most of that gap came from DLPFC; for SpatialPCA, PRECAST and DR-SC most came from STARmap and MERFISH. Equal tuning left linear diffusion first among the training-free methods, and gains seen on the development sections did not carry over to the test sections. CellCharter and MENDER were behind the baseline on the original sections, mostly on DLPFC (MENDER not separably so with matched clustering), but ahead of it on the whole-brain MERFISH sections with atlas labels when each used its own clustering; with matched clustering CellCharter and STAGATE were level with it (within 0.013). The ranking of methods therefore changed with the data and with how the labels were made. With the benchmark mixture on the unchanged embedding, the baseline is a useful reference for low-count data with large contiguous domains, such as these brain data. It is not a generally best method, and its rank depended on the clustering step. Its weak point is the fixed smoothing scale: on simulated domains three spots wide, smaller than its smoothing range, it fell to 0.301 ARI while most deep and Bayesian methods of the reduced design stayed above 0.7 (Supplementary Note 6). Real annotated domains in these data were larger, and there the smallest domains gained the most from smoothing.

The gain of smoothing over PCA followed the counts per spot or cell. It was largest on STARmap and MERFISH (0.41 and 0.37 ARI; median counts 300 to 600 and about 250 per cell), smaller on DLPFC (0.15; 2000 to 5300 per spot) and absent on Stereo-seq and breast cancer (7100 to about 21,000). Averaging each spot with its neighbours removes sampling noise, which is largest when counts are low, and the gain grew with distance from the nearest boundary. Technology, panel size and tissue change together with depth across these datasets; thinning the deep sections tested depth directly. When the breast cancer section and the three Stereo-seq sections were thinned to 3000, 1000 and 300 counts per spot (Additional analyses (x)), the gain rose from −0.065 at full depth to +0.039, +0.125 and +0.206 ARI on average, and it was larger at 300 counts than at full depth on all 4 sections (Supplementary Figure S8 and Supplementary Table S24), about half the gains on STARmap and MERFISH (0.41 and 0.37). At similar depth the thinned sections gained less than DLPFC (+0.039 at 3000 and +0.125 at 1000 counts, against +0.149 at 2000 to 5300), and much of the gain at 300 counts came from PCA failing (ARI 0.06 to 0.10). Low depth is therefore enough to create a smoothing gain, but tissue, panel and technology also add to it. Graph convolution is known to act as a low-pass filter (56, 57), so part of what graph encoders learn may be this smoothing; we did not test this. In the breast cancer section and the embryo sections the methods performed similarly, and smoothing gave no gain over PCA alone; domain area alone does not explain it, because in these sections the gain over PCA was positive for the smallest domains and negative for the largest. The Stereo-seq annotation is itself a spatial clustering of the same data, and its Cavity class may partly reflect low counts; excluding it changed the order of methods, and linear diffusion fell from rank 11 to 14 of 15. The breast cancer annotation is histological, and the tested pipelines agreed poorly with it (ARI 0.04–0.31 against its four classes), so differences of a few hundredths on that one section may be close to noise. The brain/other contrast also rests on one breast cancer section and three embryo sections of one study, and tissue, technology and counts per spot change together across these datasets; a general brain-versus-non-brain claim would need an independently annotated non-brain cohort with several donors. On single-cell MERFISH data, neighbouring cells often belong to different cell types, and the best-fitting mixture may then describe cell types rather than regions, which may explain why likelihood and ARI disagree there. For a practitioner, the results suggest including a smoothing baseline as a reference, choosing the clustering step deliberately and reporting its variance. These results agree with recent benchmarks (15, 17–19, 22). Kang et al. showed that the choice of clustering algorithm changes results, and InSTability showed where repeated runs disagree; this study adds the size of the change from initialisation and random seed alone on fixed embeddings of 14 methods, compared with the variance between training seeds. With 7 groups, gains below about 0.17 ARI could not be detected with 80% power; the 0.03 to 0.05 gains usually reported would need many more independent datasets or donors than any current benchmark has.

The clustering seed also mattered beyond ARI: on DLPFC, two R mclust seeds whose fits differed by more than 0.1 ARI (16% of the pairs) shared a median Jaccard index of 0.58 of the top-50 markers of matched domains, against 0.89 for fits within 0.05 ARI, so a seed-driven change in ARI also changes the genes reported for a domain. This rests on one dataset and two methods.

### Recommendations

Table 2 lists what we recommend reporting, why, and the evidence for each item in this study.

**Table 2.**
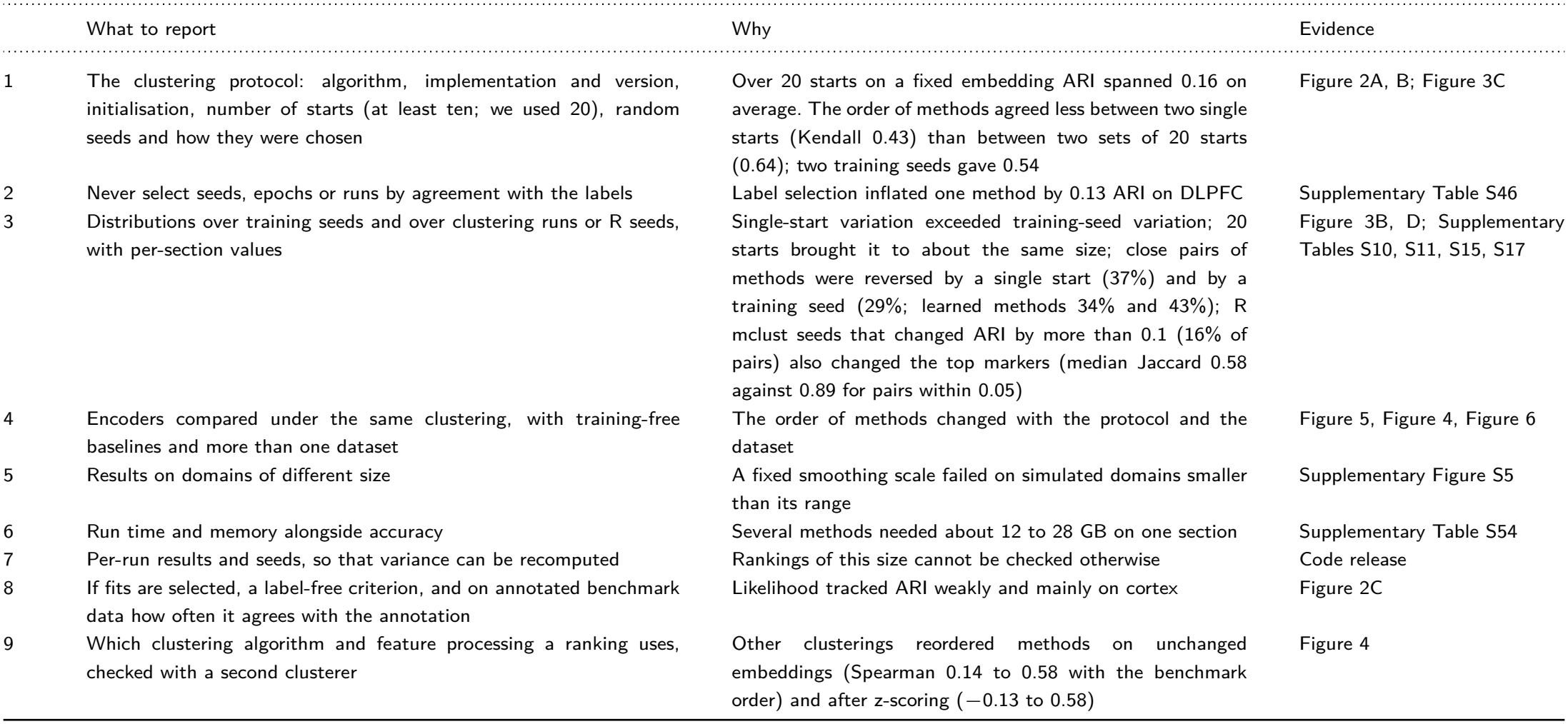
Reporting checklist for spatial domain identification methods.

|  | What to report | Why | Evidence |
|---|---|---|---|
| 1 | The clustering protocol: algorithm, implementation and version, initialisation, number of starts (at least ten; we used 20), random seeds and how they were chosen | Over 20 starts on a fixed embedding ARI spanned 0.16 on average. The order of methods agreed less between two single starts (Kendall 0.43) than between two sets of 20 starts (0.64); two training seeds gave 0.54 | Figure 2A, B; Figure 3C |
| 2 | Never select seeds, epochs or runs by agreement with the labels | Label selection inflated one method by 0.13 ARI on DLPFC | Supplementary Table S46 |
| 3 | Distributions over training seeds and over clustering runs or R seeds, with per-section values | Single-start variation exceeded training-seed variation; 20 starts brought it to about the same size; close pairs of methods were reversed by a single start (37%) and by a training seed (29%; learned methods 34% and 43%); R mclust seeds that changed ARI by more than 0.1 (16% of pairs) also changed the top markers (median Jaccard 0.58 against 0.89 for pairs within 0.05) | Figure 3B, D; Supplementary Tables S10, S11, S15, S17 |
| 4 | Encoders compared under the same clustering, with training-free baselines and more than one dataset | The order of methods changed with the protocol and the dataset | Figure 5, Figure 4, Figure 6 |
| 5 | Results on domains of different size | A fixed smoothing scale failed on simulated domains smaller than its range | Supplementary Figure S5 |
| 6 | Run time and memory alongside accuracy | Several methods needed about 12 to 28 GB on one section | Supplementary Table S54 |
| 7 | Per-run results and seeds, so that variance can be recomputed | Rankings of this size cannot be checked otherwise | Code release |
| 8 | If fits are selected, a label-free criterion, and on annotated benchmark data how often it agrees with the annotation | Likelihood tracked ARI weakly and mainly on cortex | Figure 2C |
| 9 | Which clustering algorithm and feature processing a ranking uses, checked with a second clusterer | Other clusterings reordered methods on unchanged embeddings (Spearman 0.14 to 0.58 with the benchmark order) and after z-scoring (−0.13 to 0.58) | Figure 4 |

### Limitations

The published deep and Bayesian methods were run with default or published settings, without a tuning budget; the equal-tuning arm covered only the training-free methods, so the results do not show what each deep method can reach with tuning (we could not reproduce HiSTaR’s per-section tuning), and every comparison with them is at the documented benchmark settings. The reference baseline was chosen after the means were seen, and the comparisons with it are exploratory; without DLPFC the comparisons change (Supplementary Table S26). All conclusions apply to the setting in which the annotated number of domains is given. The main ranking uses one clustering model, the tied Gaussian mixture that is also the baselines’ own; the other clusterings were applied to the seed-0 embeddings only, with one setting each; Leiden did not always reach the annotated number of domains, and SEDR’s embeddings did not reproduce exactly. The re-clustering used seed 0 only. The variance shares rest on seven sections in the crossed design and on the seed-0 embeddings in the re-clustering, where the training seed cannot be separated from method × section. The shares describe the methods and the eight clusterings chosen here and would differ for other sets. The crossed design uses single starts, and the training-seed references for the swap rates and the rank agreement include the spread of the best-of-20 pick. The marker-gene analysis covers DLPFC and two methods. The provenance of every label set is in Supplementary Table S3. Four methods (and GraphST on DLPFC) were run with one seed in the published pipelines and BayesSpace on Visium only (Supplementary Table S5), so seed variance on the first three datasets is unavailable for them; no method fixes all its random seeds internally (Methods). Five methods exceeded the 12 GB cap of the benchmark machine or were stopped by its free-memory guard on the largest Stereo-seq section (up to 28 GB) and were rerun on a server with 125 GB RAM; those runs used a different CPU, so their run times are not compared with the rest, and the memory figures describe these implementations on this section, not the methods in general. NichePCA’s default workflow aggregates all genes before PCA; its package also offers other orders of these steps. The MOSTA annotation includes a “Cavity” class that covers 15– 24% of the bins of the three sections and has a median UMI count per bin of 0.5–0.9 times that of the other bins, so this class may partly reflect low count depth. Settings were the same on every dataset except where a tutorial prescribes technology-specific values (GraphST’s Stereo-seq mode; BASS’s gene selection and cluster number, set on DLPFC and reused on breast cancer and Stereo-seq; Supplementary Table S4); other dataset-specific tutorial settings (for example SEDR’s Stereo-seq graph or Spatial-MGCN’s configuration for this breast cancer section) were not used, and neighbourhood radii were expressed in spot or bin spacings, which on Stereo-seq bin50 data covers a smaller physical area than on Visium; on the square bin grid a six-nearest-neighbour graph also has ties among equidistant bins. The initialisation and R mclust experiments use one seed-0 embedding per section and method; training-seed variance was measured in the crossed experiment on seven sections and nine methods only. Three of the five datasets are brain tissue, and the non-brain data comprise one breast cancer section and three embryo sections of one study; Slide-seq, Xenium and Visium HD data are not covered; the held-out MERFISH sections (up to 32,047 cells) come from one animal, several methods did not finish on them, and their means are descriptive. The simulation used the expression profiles of a development section on which the baseline settings were chosen, and its noise level made most methods reach ARI above 0.8, well above their real-data values; it varies domain size and shape but not cell composition, and its deep methods ran a reduced design without intervals. For the added methods and the whole-brain MERFISH sections the main values use each method’s own clustering; matched clustering is shown as a check (Figure 6D, E). SEDR failed on the held-out and simulated data with an error in its R mclust call, which we did not modify. The STARmap and MERFISH annotations were drawn by the BASS authors, and BASS was among the most accurate methods on these data; results without them (and without Stereo-seq) are in Supplementary Table S31. The MOSTA tissue annotation is a spatially constrained Leiden clustering of the same expression data, named from marker genes, which may favour methods similar to that clustering, and the breast cancer annotation was drawn by the SEDR authors from the H&E image; we did not verify either annotation independently. The 10x breast cancer and MOSTA data are also the showcase data of several benchmarked methods, and BASS selects its own genes, which may be part of its advantage; both could favour those methods. SpatialPCA, PRECAST, DR-SC, CellCharter, MENDER and Novae were run with published settings and their own clustering; SpatialPCA used its DLPFC tutorial settings on every dataset; GraphBG could not be installed. Results with a misspecified or label-free *K* are reported in Supplementary Table S52. All runs used one CPU thread, except the reruns on the 125 GB server, where DeepST and NichePCA used several cores, so run times are not representative of GPU use. ARI is the primary metric; other metrics are in Supplementary Table S7.

## Data availability

DLPFC: spatialLIBD (count matrices; http://spatial.libd.org/s patialLIBD) and the SEDR analyses repository (layer annotations; https://github.com/JinmiaoChenLab/SEDR_analyses) (11, 23). STARmap and MERFISH with domain annotations: BASS-Analysis repository (https://github.com/zhengli09/BASS-Analysis) (25), for the data of the original studies (24, 26). Breast cancer: 10x Genomics dataset V1_Breast_Cancer_Block_A_Section_1 (https://www.10xgenomics.com/datasets/human-breast-cancer-block-a-section-1-1-standard-1-1-0) (27), annotation from the SEDR analyses repository (28). Stereo-seq: MOSTA atlas, CNGB STOmics database STDS0000058 (https://db.cngb.org/stomics/mosta/) (29). Allen MERFISH (Zhuang-ABCA-1) and CCF registration: Allen Brain Cell Atlas (https://portal.brain-map.org/atlases-a nd-data/bkp/abc-atlas, accessed 4 November 2026) (49). osmFISH and BaristaSeq: SDMBench release (Figshare articles 22565194 and 22550074) (14). Code, download scripts with checksums, environment lock files, per-run records (host, threads, memory limit, failure reason and retries; Supplementary Table S55), the analysis plans with their commits and dates, and the commands that regenerate every number, table and figure are described in the release notes of the code release. A clean-environment check reproduced the recorded ARI of linear diffusion and PCA exactly and, from the archived records, regenerated every number and every table built from run records byte for byte, and Figures 2–6 and Supplementary Figures S1, S2, S4, S5, S7 and S8 pixel for pixel; the comparison with earlier benchmarks, the provenance table and the failure summary (Supplementary Tables S1, S3 and S55) are compiled by hand. The domain maps of DLPFC, breast cancer and Stereo-seq (Figures 1 and 7A, Supplementary Figures S3 and S6A) were coloured from stored renderings of the same runs. The source code, analysis scripts, and benchmarking records will be made publicly available in a dedicated repository. Repository links and archival identifiers will be provided in a subsequent version of this manuscript.

## Supplementary data

Supplementary data are available with this preprint.

